# Beyond objects: texture-based annotation of volumetric bioimaging data with interpretable 3D descriptors

**DOI:** 10.64898/2026.12.02.766759

**Authors:** Aurimas Narkevicius, Ronald Seidel, Luca Curcuraci, José María Mateos, Dominik Olszewski, Cornelia Bircher, Urs F. Greber, Richard Weinkamer, Luca Bertinetti

## Abstract

The three-dimensional organization of pores, fibers, trabeculae, and membranes is fundamental to biological materials and tissues. Volumetric imaging increasingly reveals these patterns, yet automated annotation remains challenging when structural domains are defined by texture rather than discrete boundaries. Here we introduce FRESH3D (Fourier Radial Expansion by Spherical Harmonics in 3D), a compact, computationally efficient, and interpretable descriptor of local 3D texture. It is obtained by expanding the Fourier-transform modulus of image subvolumes in a radial-spherical harmonic basis, separately encoding characteristic length scales and directional organization. The descriptor supports orientation-sensitive and rotation-invariant analysis and is integrated into a modular machine-learning workflow that generates dense texture annotations without manually labelled training data, while retaining expert input for parameter selection and class interpretation. It can be applied to binary and grayscale volumes from different imaging modalities, provided that the subvolume size is matched to the characteristic texture length scale. We demonstrate the workflow on binarized micro-CT data of sea urchin stereom and grayscale FIB-SEM data of cubic-membrane networks in adenovirus-infected cells. By providing a compact representation of local 3D architecture, FRESH3D enables systematic investigations of structural heterogeneity across large datasets, laying the groundwork for quantitative studies of structure-function relationships.

## 1. Introduction

The functional properties of biological systems depend not only on molecular composition, but also on how matter is organized in three dimensions across a range of length scales^1–3^. This organizing principle recurs from the macroscopic architecture of skeletal and structural materials like bone, wood, nacre, porous echinoderm skeletons, fibrous connective tissues down to the subcellular scale, where membrane systems, organelle networks, and even protein assemblies acquire their function from characteristic spatial arrangements rather than from composition alone. Fibrillar collagen or amphiphilic structural proteins, which phase-separate into layered stacks that template meso-scale order^4–6^, together with highly ordered membrane stacks across diverse biological systems^7,8^ are prime examples. At every one of these scales, function is carried by local structural motifs, e.g. fibers, trabeculae, pores, lamellae, protein arrays, and membrane stacks, whose arrangement governs mechanical, transport, optical, or biological performance. Crucially, each such motif is characterized by two largely independent quantities: the characteristic length scale of the spacing or periodicity of the repeating units and a directional organization defined by its anisotropy and preferred orientation. These motifs are typically repetitive but rarely perfectly periodic as biological structures often combine order and disorder in ways that are central to their function rather than incidental noise. Controlled disorder, for example, can reduce mechanical anisotropy in fibrous or trabecular materials^9^ or modulate structural coloration and its angular dependence in biological photonic structures^10–12^. Since the pioneering work of D’Arcy Thompson^13^, classifying such motifs and mapping where they occur within a sample has been central to understanding biological materials, tissues and cells, with far-reaching implications for fundamental and applied research across medicine, biomechanics, biophysics, and biomaterials engineering. Because the defining features of the motifs of biological structures and their directional organization are inherently three-dimensional properties, characterizing them from two-dimensional sections or projections is fundamentally limited: apparent similarities or differences between motifs in a single plane can be artifacts of sectioning angle rather than true structural properties.

Modern optical, electron, and X-ray imaging methods now overcome this limitation, making it possible to study and classify such architectural motifs directly in three dimensions^14–18^. This is perhaps most impressive at the cellular scale, where volume electron microscopy now can resolve the three-dimensional ultrastructure of whole cells and tissues^19–21^. However, the increasing size and complexity of volumetric bioimaging datasets have created a major annotation bottleneck. Historically, many structural analyses were performed manually on two-dimensional sections^22–24^ or by expert inspection of limited image regions^25,26^. This is no longer practical for large 3D datasets. Manual annotation is time-consuming, susceptible to observer bias and hard to document in a way that supports FAIR data practices^27^.

Machine-learning and deep-learning methods have already addressed this issue and transformed biological image segmentation in the past decades, particularly when the targets are discrete objects with recognizable shapes, strong contrast, and well-defined boundaries^28–35^. Prime examples are the large-scale organelle annotation in whole-cell electron microscopy^36^ and reconstruction of neuronal anatomy in connectomics-scale volumes like for the visual-neuron morphology in the fruit fly^21^. Many important problems, however, cannot be framed as object detection. In biological materials, tissues, and some cellular ultrastructures, for example, the visual distinction between regions can be better defined by local 3D texture. However, texture-based annotation poses several specific challenges. First, texture classes, rather than being discrete, can gradually fade into each other. Second, similarity between textures is intrinsically three-dimensional: structures that appear distinct in a single 2D slice may be identical in 3D up to rotation, whereas structures that look similar in projection can differ in their 3D spatial organization or characteristic length scale. Third, as a direct consequence, generating voxel-wise ground truth by a human annotator for such textures is ambiguous and prohibitively time-consuming.

Texture analysis has traditionally relied on statistical descriptors such as gray-level co-occurrence features^37^, Gabor and wavelet filter banks^38^, and local binary patterns^39^. These approaches have been extended to volumetric data, notably in medical radiomics, for quantitative texture characterization within predefined regions of interest^40^. Three-dimensional filter banks are also used for voxel-wise annotation in interactive tools such as ilastik^41^ and Dragonfly 3D World (Comet Technologies Canada Inc.), but their application across multiple scales and orientations can entail substantial computational and memory costs and typically requires supervised classification. Three-dimensional LBP and spherical-harmonic-based descriptors provide alternative representations of local structures centered on individual voxels, including efficient methods for rotation-invariant characterization and voxel-wise classification^42–45^. However, these approaches have predominantly been applied to local pattern recognition, object detection, or supervised segmentation. For heterogeneous textures, the defining features often lie instead in their characteristic spatial correlations and directional organization, which can persist despite small variations in periodicity and shapes of individual structural motifs. Descriptors that emphasize these statistical properties rather than the arrangement of structures relative to a reference voxel are therefore particularly attractive for texture-based annotation.

Here, we introduce FRESH3D (Fourier Radial Expansion by Spherical Harmonics in 3D), a compact and physically interpretable descriptor of local 3D texture based on expanding the magnitude of the local Fourier transform in a radial-spherical harmonic basis. By discarding Fourier phase information, FRESH3D emphasizes spatial correlations while reducing sensitivity to the precise positions of structural motifs. Its radial and angular components capture characteristic structural length scales and directional organization, respectively, allowing textures with different spatial correlations to be distinguished even when they share similar local features. The resulting representation supports both orientation-sensitive and rotation-invariant comparisons, including higher-order bispectrum invariants. Integrated into a computationally lightweight workflow, FRESH3D enables unsupervised voxel-wise texture annotation of large volumetric datasets without manually labelled training data.

Note that we refer to ‘texture’ throughout this work to denote local three-dimensional image intensity distribution, deriving from spatial or structural organization (arrangement of pores, fibers, membranes, or similar motifs). This is different from how it is used in materials science and crystallography, where it denotes the orientation distribution of crystallites within a polycrystalline sample, a related but conceptually distinct problem that has recently also been addressed via tomographic reconstruction also using (hyper)spherical harmonic expansions^46^.

## 2. Methodology

### Workflow at a glance

The full pipeline follows a classical texture-analysis strategy (Fig. 1): local cubic subvolumes are sampled from the input volume; the modulus of the 3D Fourier transform (FT) of each subvolume is expanded in a radial–spherical harmonic basis to yield a compact descriptor (vector); these vectors are embedded, clustered, and used to train a lightweight classifier. The classifier is then applied to vectors computed from volumes extracted on a dense grid of the input dataset and the resulting sparse classification is interpolated to produce a voxel-wise annotation. The central contribution of this work is a 3D feature-extraction step that compresses each subvolume into a compact descriptor, preserving the characteristic length scales and directional organization essential for a texture-based annotation workflow. The vector’s coefficients are indexed by radial function k, spherical-harmonic degree l, and order m, so that the distribution of weight across these indices can be read directly in structural terms. The downstream steps are modular and can be adapted to different datasets.

**Fig. 1.**
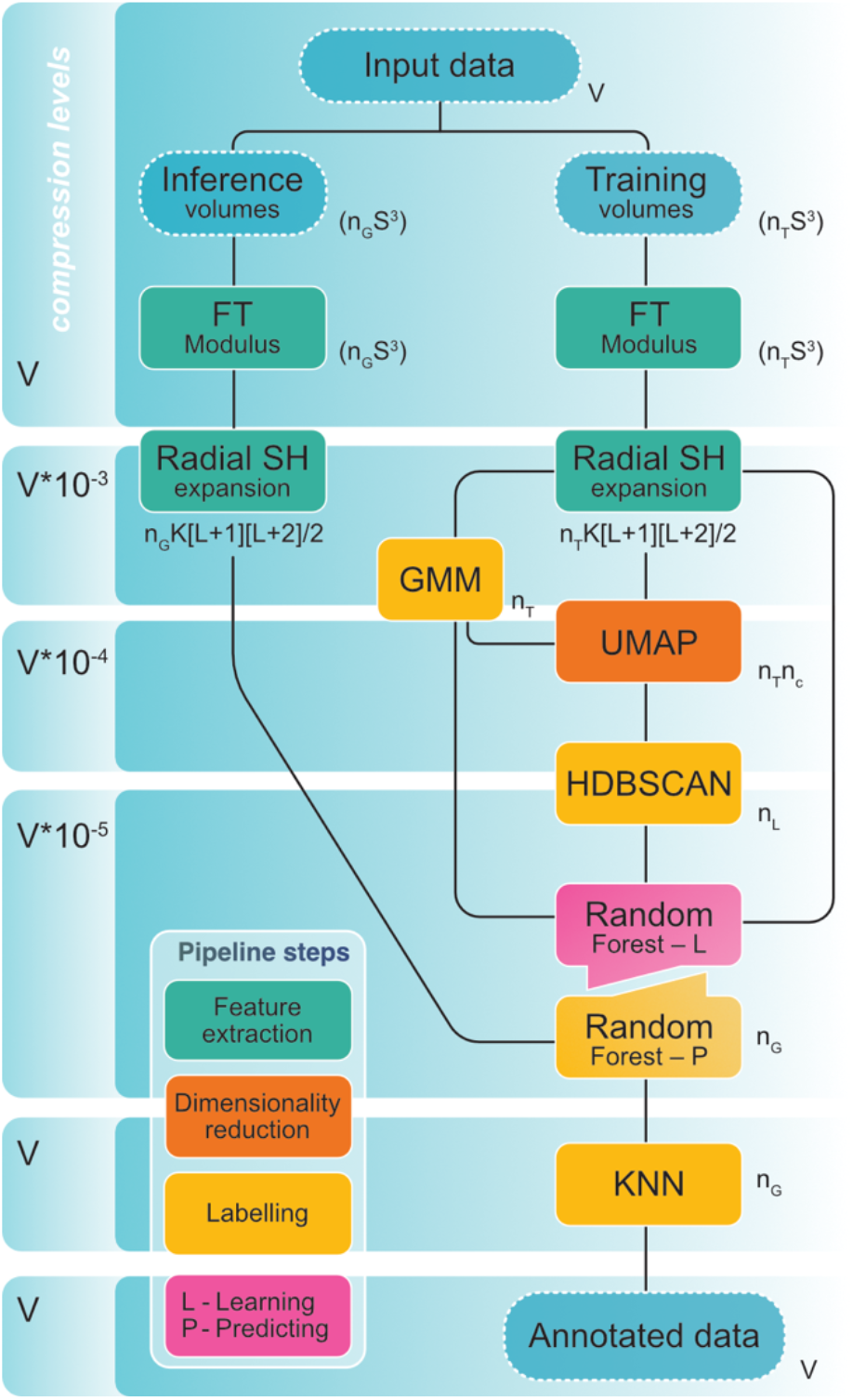
Workflow for lightweight 3D texture-based annotation of volumetric bioimaging data. From top to bottom: local cubic subvolumes are sampled from the input 3D image along two branches. In the training branch (right), randomly sampled subvolumes are transformed into Fourier moduli (FT Modulus) and expanded in a radial–spherical harmonic basis (Radial SH expansion) to obtain compact FRESH3D descriptors. These are used to identify texture classes through dimensionality reduction and clustering (UMAP and HDBSCAN), or through probabilistic mixture modeling (e.g. a Gaussian Mixing Model, GMM). The resulting automatically generated labels are used to train a random-forest classifier (Random Forest L). In the inference branch (left), descriptors are computed from subvolumes sampled on a regular, overlapping grid and classified using the trained model (Random Forest P). The resulting sparse predictions are interpolated (e.g. with a k-nearest neighbors classifier, KNN) to produce a dense, voxel-wise texture annotation. The lettering refers to the following quantities: V denotes input volume size in voxels, S is edge length in pixels of a cubic subvolume, n_T_ and n_G_ are respectively the number of random training and of on grid inference volumes, K and L are the radial and angular truncation parameters, n_C_ is dimensionality of the embedding space, n_L_ number of labelled clusters. The shaded levels indicate the approximate number of numerical values handled at successive stages; quantities in parentheses are not permanently stored. Each subvolume is represented by a descriptor approximately three orders of magnitude smaller than its original voxel array.

We evaluate this workflow on binary micro-CT and grayscale FIB-SEM volumes, together with a synthetic benchmark and repeated runs to assess performance and reproducibility.

### 2.1 Feature extraction

#### 2.1.1 Input data and local subvolume sampling

The workflow operates on 3D grayscale or binary image volumes; binary datasets are particularly well suited to the present implementation because the contrast in the modulus of the Fourier transform is larger. Local texture is characterized on cubic subvolumes of edge length *S* sampled from the input volume. *S* defines the local field of view and is one of the most important choices in the pipeline: it should be large enough to capture the dominant structural correlations of interest, but not so large that distinct textures are systematically observed within one subvolume. As a rule of thumb, *S* should span roughly at least two to three times the largest correlation distance to be resolved (i.e. the characteristic distance of a motif unit). Given the high speed and lightweight nature of the pipeline, an appropriate *S* can be determined empirically based on a quick inspection of the coarse annotation results (see 2.2.1). A training set is generated by sampling n_T_ subvolumes at random positions or on a coarse grid throughout the volume.

#### 2.1.2 Local modulus of the Fourier Transform

For each subvolume, the 3D Fourier transform is computed and its modulus retained. This maps real-space intensity fluctuations into a spectral representation in which repeating structures with specific distance correlations produce enhanced signal at characteristic frequencies and directions. The FT modulus is the natural starting point for local texture analysis: it is invariant to translation of the subvolume, equivariant under rotation (i.e. a rotation of the input produces an equivalent rotation of the modulus), and centrosymmetric, properties that make it well suited to expansion in spherical coordinates. FT modulus is also useful in speeding up calculations because it can be trimmed to a good extent without losing important information about the texture. Intuitively, the radial distance of a signal in the Fourier domain encodes characteristic spatial periodicities, while its angular distribution encodes preferred orientations. The broadness of the signals informs about degree of order.

#### 2.1.3 Radial–spherical harmonic descriptors (FRESH3D vector)

The Fourier-transform modulus is expanded in a basis of orthonormal radial functions and spherical harmonics, truncated at (*K*) radial basis functions and a maximum spherical-harmonic degree (*L*). The full discrete formulation, coefficient indexing, and radial-basis details are provided in the Supplementary Information. Because the Fourier-transform modulus is centrosymmetric, only even spherical-harmonic degrees contribute to the expansion. The expansion therefore yields *K*(*L*+1)(*L*+2)/2 coefficients, the FRESH3D descriptor or vector. For example, a subvolume of ∼70³ voxels is represented by a FRESH3D vector of 360 coefficients at *K* = *L* = 8, a compression of roughly three orders of magnitude relative to the raw voxel counts. Representation accuracy increases with the number of radial functions *K* and the angular bandwidth *L*: low *L* captures coarse anisotropy, higher *L* captures fine directional detail, and *K* controls how finely radial variation is resolved. The radial basis can be adapted to the spectral characteristics of the dataset. Oscillatory, radially localized functions, such as Bessel or Gabor-like functions, are useful for representing spectra with distinct radial peaks associated with characteristic periodicities, whereas smoother functions, such as Gaussian-type or Slater-type orbitals, provide alternative representations for more broadly distributed spectral intensities. The choice of basis therefore controls how radial information is represented at a given truncation level (*K)*, without changing the spherical-harmonic description of directional organization.

#### 2.1.4 Note on mixed subvolumes and continuous texture spaces

In many practical cases, subvolumes contain mixtures of several structural components, especially near domain boundaries, or in grayscale data where multiple organelles, membranes, or background contribute to one subvolume. Consequently, the descriptor space is often continuous rather than composed of cleanly separated clusters. The downstream analysis therefore aims not only to identify pure texture classes but also to treat mixed subvolumes transparently, retaining probability or confidence estimates that can flag uncertain regions or that can be exported as confidence maps.

### 2.2 Dimensionality reduction, clustering and classifier training

#### 2.2.1 Embedding and clustering

Descriptors from the training set are standardized feature-wise before dimensionality reduction, to bring the individual features (expansion coefficients) to comparable numerical scales across the sampled training subvolumes. The same transformations are subsequently applied to descriptors from the full volume. The resulting vectors are embedded in a lower-dimensional space of dimensionality n_C_ that preserves relationships between similar textures (here UMAP^45^). A clustering algorithm then groups (in n_L_ labels) feature vectors that have similar representations in the embedding space. All the points that cluster in the same region get assigned to the same class; each point has also a probability of belonging to that class. HDBSCAN^46^ is a good default clustering algorithm because it accommodates variable-density clusters and does not force every point into a cluster. Alternatively, since descriptors frequently represent mixtures of pure components, a probabilistic mixture-model approach such as a (Bayesian) Gaussian mixture model^47^ can be used either to bias the embedding before clustering or to serve directly as classifier targets. Either route defines texture classes without manual voxel-wise annotation. Expert inspection remains important at this stage, because the number and separateness of the recovered classes depend on the embedding, clustering, and mixture models parameters, which may need tuning to reflect a meaningful scientific interpretation. The labels assigned to the training points by the classifier can then be transferred to a coarse regular grid using, for example, distance-weighted k-nearest-neighbor interpolation^48^.

#### 2.2.2 Classifier training

The cluster assignments and their probabilities are used as targets to train a standard supervised classifier which maps FRESH3D descriptors to labels; here a random forest^49^ is used because it trains quickly on modest feature-vector datasets.

### 2.3 Dense sampling classification and volumetric annotation

For the final segmentation, n_G_ subvolumes are extracted on a regular grid over the full volume with spacing *s* ≤ *S* to ensure smooth output. The same feature extraction (Section 2.1) is applied to each of them, and the trained classifier predicts a label together with, where available, a confidence value, resulting in a sparse grid of labelled positions. These are propagated to a voxel-wise annotation by a distance-weighted k-nearest-neighbors^48^ rule, which can be viewed as an upsampling of a sparse label field. The resulting voxel-wise map should therefore be interpreted as a rendering of a subvolume-scale texture annotation rather than as an independent per-voxel classification (segmentation). The physical scale represented by the label is set primarily by the subvolume size *S*, whereas the grid spacing and interpolation determine the sampling density and smoothness of the final rendered annotation.

### 2.4 Rotation-invariant annotation

The FRESH3D vector supports both an orientation-sensitive and a rotation-invariant annotation mode. The latter can be enabled by recomputing the lightest part of the pipeline rather than redesigning it or rerunning the sampling and descriptor extraction. When orientation is meaningful, the full FRESH3D coefficients vector is retained. When motifs should be grouped regardless of alignment, rotationally invariant quantities are computed from the already computed harmonic coefficients as coefficient norms at each spherical-harmonic degree *L,* norms aggregated across degrees^50,51^, or as bispectrum invariants^52,53^, computed either separately for each radial index or jointly across radial indices. The two choices trade compactness against discriminative power: coefficient norms are maximally compact but discard the relative phase between harmonic degrees, whereas the bispectrum retains this phase information across degrees and is therefore more sensitive to angular structure at a fixed length scale, at the cost of a significantly larger descriptor. Norms are thus preferable when textures differ mainly in characteristic length scale, and the bispectrum when they differ in fine directional organization. Structures equivalent up to rotation then yield similar invariant vectors and cluster together, which is valuable for comparing repeated motifs across a specimen or across datasets that cannot be registered to common axes^54,55^.

### 2.5 Note on practical performance

For the volumes considered here (up to ∼1500³ voxels), the complete workflow runs in under an hour on a workstation (NVIDIA RTX 2080 Ti, Intel i7-9700, 32 GB RAM), making it suitable for iterative exploratory work under in-house, laboratory settings. On a laptop equipped with an intel i9-9880H and with a RAM of 32 Gb the same workflow could run in about 3h (CPU only).

## 3. Results

We demonstrate the workflow using two volumetric datasets that span the range of scenarios the method is designed to address. The first is a binarized micro-CT volume of sea urchin stereom, a calcitic bicontinuous network. Here, the regions of interest are clearly delimited texture motifs whose preferred direction is biologically meaningful. This dataset exercises the orientation-sensitive mode and provides a comparatively clean test of whether descriptor space is clustering-amenable. The second is a grayscale FIB-SEM volume from cultured cells infected with adenovirus (AdV) containing a cubic-membrane network. In this case, the intracellular subvolumes typically consist of mixtures of several components, with no natural foreground mask available. The same motif repeats in multiple orientations, and the data are affected by acquisition noise and intensity gradients. This dataset tests the rotation-invariant mode alongside the weakly supervised variant of the pipeline. Together the two cases test the method along three independent axes: (i) both descriptor modes (orientation-sensitive and rotation-invariant); (ii) both binary and grayscale inputs; and (iii) both fully unsupervised and weakly-supervised labeling.

### 3.1 Dataset: sea urchin stereom network (binary)

This dataset is a binarized micro-computed tomography volume of a portion of the endoskeleton of sea urchin (*Strongylocentrotus purpuratus*) which is a complex porous and lightweight construction made of calcitic building blocks offering robust mechanical support to the animal. The sea urchin test (i.e. the rigid endoskeleton) is composed of individual curved plates arranged in alternating column pairs (Fig. 2A). Each test plate has a large primary tubercle and several smaller ones, serving as attachment sites for the spines (Fig. 2B). At the micrometric level, the plates exhibit a characteristic porous structure called stereom, a complex, bicontinuous network of calcitic trabeculae and pores (Fig. 2C-H). The architecture of the trabecular network is heterogeneous across different regions of the plates, with variations in trabecular orientation, dimensions, and average spacing. This heterogeneity, which has been referred to as structural polymorphism^56^, has been described in several publications^22,23^ in the context of phylogeny, and its mechanical and physiological functions ^57–60^. With this example dataset, we show that our workflow can effectively classify the different stereom types, characterized by distinct local microarchitectures, in a portion of a test plate encompassing one primary tubercle (Fig. 2B). In the considered volume, at least five different polymorphs can be visually recognized (see annotations in Fig. 2E-F) associated to intrinsic structural differences in virtual sections. Others, while sharing a similar local architecture, cannot be resolved by eye as either an individual motif when viewed in different orientations or as genuinely distinct motifs (see regions 5a – 5c in Fig. 2E-F). This ambiguity is addressed by comparing the orientation-aware and orientation-invariant versions of the workflow.

**Fig. 2:**
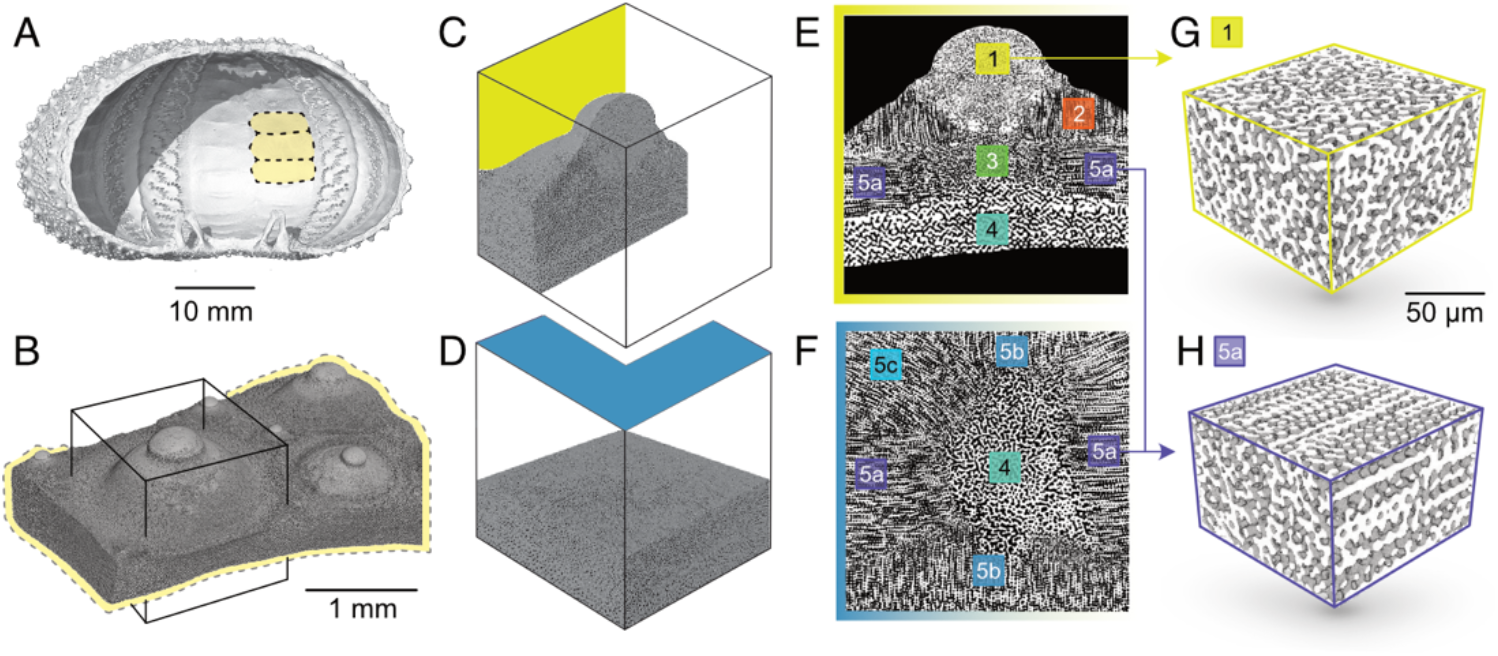
Sea urchin stereom test dataset and visually identified structural regions. (A) Three-dimensional rendering of the binarized micro-CT volume of a sea urchin test. (B) Individual test plate showing the location of the analyzed volume around the primary tubercle. (C,D) Three-dimensional renderings of the analyzed stereom volume (1500^3^ voxels, 1.3 µm isotropic voxel size), showing the positions of the orthogonal virtual sections displayed in E and F. (E,F) Corresponding virtual sections through the trabecular network, with regions of distinct microarchitecture identified and labelled by visual inspection. The cube length in C,D is 1.95 mm. (G,H) Representative subvolumes from regions 1 and 5a, respectively, illustrating differences in trabecular arrangement, characteristic spacing and directional organization. The identified regions range from the fine stereom near the tubercle tip to the coarser trabecular network toward the plate base. Regions 5a–5c seem to exhibit similar local architecture in different orientations.

#### 3.1.1 Rotationally equivariant (orientation-sensitive) segmentation

To apply the workflow in an orientation-sensitive way, the original dataset, consisting of 1500^3^ voxels, was first randomly sampled with n_T_ = 10000 training subvolumes of size *S*=71^3^ voxels. This choice allows to capture periodicities typical of all of the different visually recognizable regions: from the fine network observed at the tip of the tubercle (region 1 in Fig. 2E) to the robust structures at the base of the plate (region 4 in Fig. 2E-F).

Representative 3D FT moduli of two stereom (region 1 and 5a in Figure 2E-F) and their 3D rendering are shown in Figure 3A. The radial–spherical harmonic expansion reconstructed these FT moduli to good approximation already at moderate truncation, with angular degree L=8 and K=8 radial functions, yielding Pearson correlation coefficients between the original and reconstructed moduli of 0.94–0.97. At this truncation, the raw orientation-sensitive FRESH3D descriptor contains 360 (float) coefficients per subvolume (that originally was represented by 71^3^, i.e. around 360k, integer values), the corresponding coefficients are shown in Figure 3B. For the orientation-sensitive stereom analysis, this raw descriptor was augmented with the corresponding amplitude and bispectrum invariants. Because the raw coefficients were retained, the augmented descriptor remained orientation-sensitive, while the added invariant components included rotation-independent information on length scale and angular structure. The resulting 10,000 augmented feature vectors were used for UMAP embedding and subsequent clustering.

**Fig. 3.**
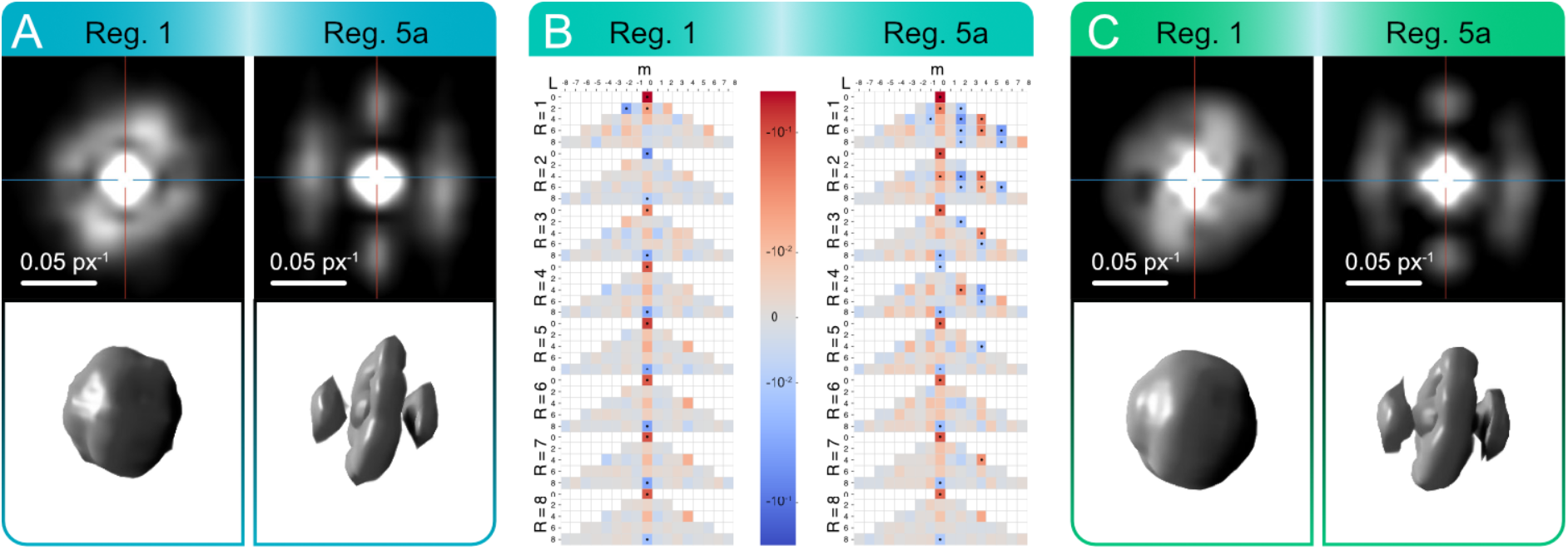
Local Fourier Transform (FT) moduli and their radial–spherical harmonic descriptors. (A) Top: XY virtual slice through the 3D Fourier-transform modulus of a subvolume representative of region 1 (left) and 5a (right) of Fig. 2E-F. Bottom: corresponding 3D rendering. (B) Raw orientation-sensitive FRESH3D coefficient vectors obtained from the radial–spherical harmonic expansion with K = 8 radial functions and angular bandwidth L = 8, yielding 360 coefficients per subvolume. (C) Radial–spherical harmonic reconstruction of the moduli in A.

When descriptors from randomly sampled subvolumes are embedded (in this case using n_C_=5 dimensions), they tend to organize into distinct regions of the UMAP feature space. This indicates that the descriptors derived from similar local textures are being mapped to nearby locations in the embedding space, which allows for easy labeling with a clustering algorithm (Fig. 4). In this case, the HDBSCAN algorithm was able, with the specific chosen parameters (see computational details in Supplementary Information) to identify n_L_=7 different labels corresponding to as many textures.

**Fig. 4.**
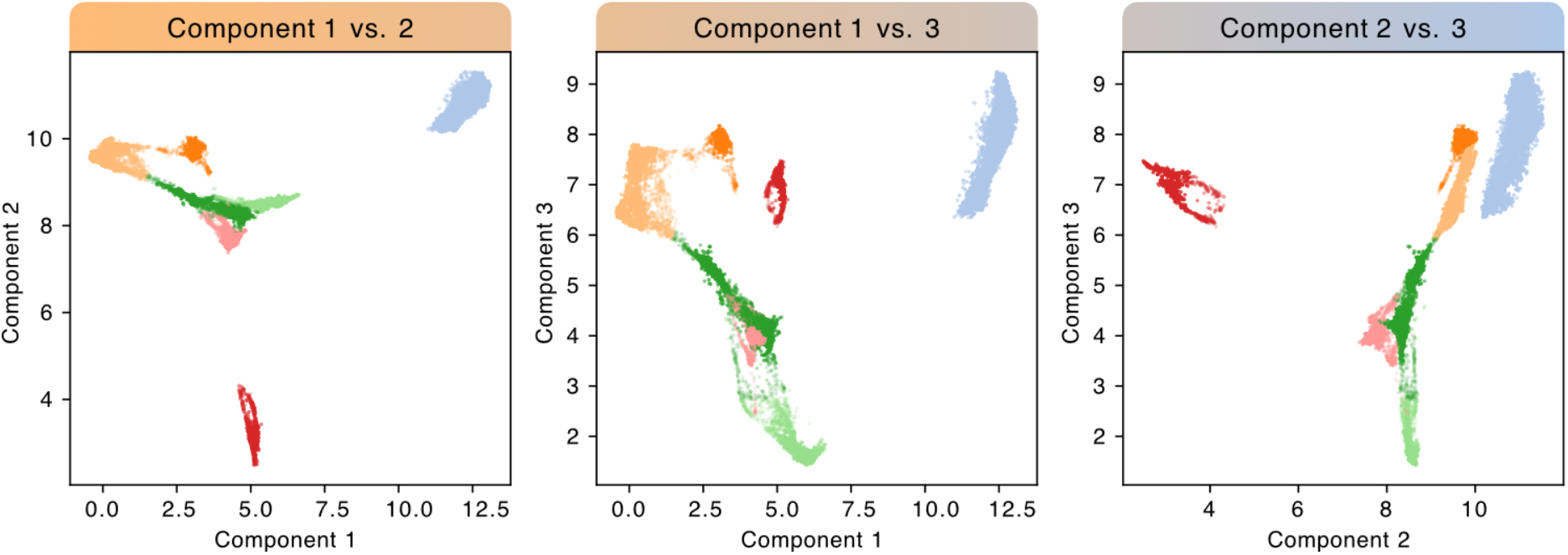
Embedding and clustering of local texture descriptors. Two-dimensional visualization of the UMAP embedding of the 10 000 feature vectors. Points are colored by the cluster label assigned with HDBSCAN. The localization of descriptors from similar textures into separated regions of the embedding space indicates that the descriptor captures texture similarity in a clustering-amenable form.

Mapping the cluster labels (from the UMAP space) back to the corresponding spatial positions (in the input volume) produces a coarse segmentation that already reflects the heterogeneity of the original stereom volume with its different microstructures (see SI Fig. S1). These labels are used to train the random forest classifier, which enables rapid inference on a denser grid of sampled positions throughout the full dataset. In this case, the whole dataset was sampled on a grid of 25 voxels separation in each spatial direction (i.e. around 65% linear overlap between two adjacent subvolumes). For each of the subvolumes sampled on this grid, the modulus of the FT was computed, as well as the corresponding enhanced feature vector, and a label was associated to it by the random forest model. This resulted in an annotated coarse grid of about n_G_=110 000 points each with an associated label and a probability of the label to belong to the assigned class. It is important to notice that, to exclude empty regions, we considered only those binary subvolumes with at least 35% and less than 92% of their voxels exhibiting values >0, corresponding to the highest and lowest mineral fractions of the stereom. The on-grid annotations are upscaled, yielding a full volumetric annotation in which each voxel is assigned a label. In this orientation-sensitive implementation, in the final segmentation, the 7 classes identified by the pipeline correspond to the seven visually delineated regions (1–4 and 5a–5c). In this mode, where orientation is treated as a feature, the three architecturally similar regions 5a– 5c are each assigned a distinct label (see Fig. 5A,B). The boundaries between labels appear spatially coherent, and little label noise is observed in the final annotation. Importantly, the workflow also highlights relatively thin regions with distinctive structural signatures that are not immediately obvious from visual inspection alone. This suggests that the descriptors capture subtle but consistent differences in 3D patterns that may be difficult to detect in slice-by-slice inspection.

**Fig. 5.**
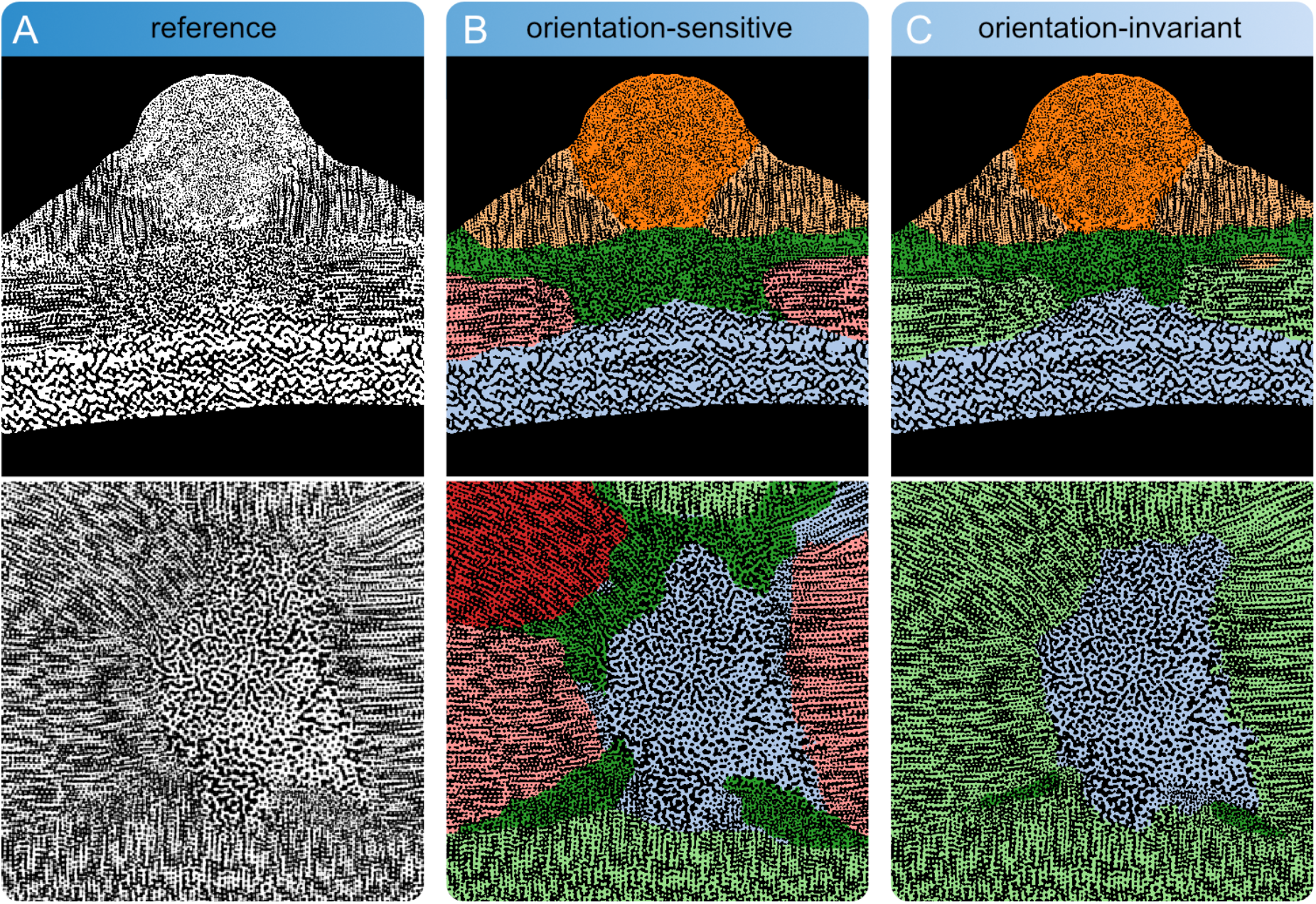
Orientation-sensitive versus rotation-invariant dense annotation of the stereom. (A) Reference virtual section of the stereom volume. (B) Dense volumetric annotation obtained with the orientation-sensitive feature vector. (C) Dense annotation obtained with the rotation-invariant feature vector, which merges structures that differ only by orientation. Colors denote class labels, for (B) they correspond to the classes identified by HDBSCAN labels shown in Fig. 4. The side length is 1.95 mm.

#### 3.1.2 Rotation-invariant analysis

The same dataset can also be analyzed using a rotation-invariant version of the descriptor, in a workflow that is almost identical to the one described in the previous section with one exception. The feature vectors do not contain the radial-spherical harmonics coefficients (i.e. the raw FRESH3D feature vectors) but rather only their amplitude or, in alternative/addition, their bispectrum^53^ (computed for each radial and angular level), which are rotationally invariant (see section 2.4). Here we built the rotation-invariant vector using the amplitude FRESH3D feature vectors at each radial and angular level and repeated the downstream steps similarly to the orientation-sensitive workflow. The structures that differ mainly by orientation but are otherwise alike in their architecture (i.e. are equivalent by rotation) are now grouped together. As a result, the number of stereom classes are reduced from seven to five in the same dataset (see Fig. 5A,C). Regions 5a-5c collapse into a single class, supporting the visual interpretation that they are the same trabecular motif in three different orientations.

### 3.2 Dataset: cellular ultrastructure (grayscale)

To test FRESH3D on grayscale cellular ultrastructure, we analyzed adenovirus-induced cytoplasmic membrane clusters, whose characteristic organization is not readily captured by conventional object-based segmentation. Such structures lack a single canonical shape: they are open, extended, space-filling networks whose identity resides in a repeating local 3D organization. Because the dataset is grayscale rather than binary, it lacks the natural foreground mask that makes binary data so convenient for restricting the analysis to meaningful regions (like in the case of the sea urchin datasets, where background voxels could be easily excluded from the random sampling). Grayscale datasets carry the additional complications of acquisition noise or intensity gradients which challenge structural-preserving binarization of the data.

To test the workflow in this setting, we annotate a subcellular pattern previously observed via focused ion beam scanning electron microscopy (FIB-SEM) volume imaging, i.e., cytoplasmic membrane clusters at late stage of adenovirus-infected human lung epithelial A549 cancer cells^61,62^. These structures displayed a texture-defined cubic-membrane like network that we termed here adenovirus membrane clusters (AMCs). AMCs have a lamellar organization akin to native crystalloid ER in phloem parenchyma cells of *Helleborus lividus*^63^. They were reminiscent of entities derived from smooth endoplasmic reticulum (ER) in COS-7 cells overexpressing ER resident proteins, such as mGFP-Sec61gamma^64^. These lamellar and sinusoidal structures frequently cohered and connected with apposed tubular membrane structures, and were collectively termed organized smooth ER (OSER)^64^. Likewise, whorls of OSER structures were also reported upon overexpression of an avian coronavirus M integral membrane protein fused to an oligomerizing ß-glucoronidase^65^. More recent studies suggests that OSER are composed of symmetrically stacked ER membrane arrays initiated by oligomerizing proteins in the ER membrane and ER membrane proliferation, and in plants, are likely involved in the sequestration of toxic metabolic intermediates in specialized cells^66^. A representative slice of the AMCs dataset is shown in Figure 6A.

**Fig. 6.**
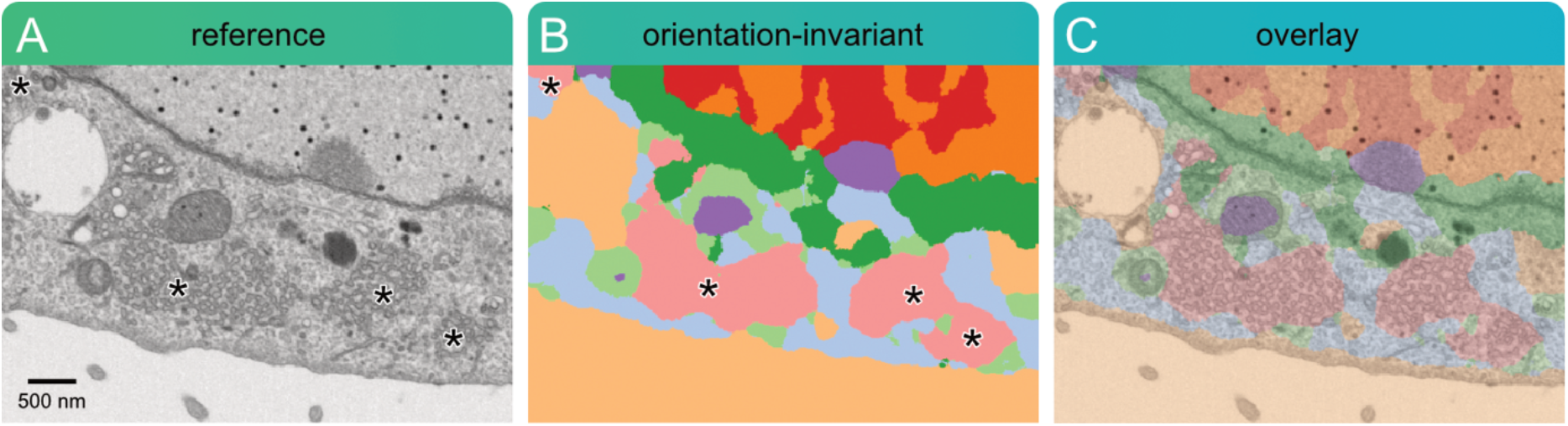
Texture-based annotation of a grayscale cellular ultrastructure dataset. (A) Virtual slice of a FIB-SEM volume of an adenovirus (AdV) infected cell containing an extended cubic-membrane network. (B) Dense annotation produced by the workflow applied in rotation-invariant mode, in which a Bayesian Gaussian mixture model generated the labels used as a target for the random forest. (C) overlay of the annotation and the original grayscale dataset. The cubic-membrane regions (indicated by asterisks in A and B) are cleanly segmented from the surrounding cytoplasm, organelles, and resin-only background.

Our specific objective was to segment the AMC regions from the surrounding cytoplasm, conventional organelles, and resin-only background. We adopted the rotation-invariant descriptor, appropriate here because the cubic-membrane network is not globally aligned and the same motif recurs in many orientations across the cell. Hence for each subvolume, we computed the norm of the harmonic coefficients at each radial and angular level. Two adaptations were required relative to the binary case. First, because grayscale data lack a binary occupancy criterion, subvolumes were admitted on the basis of mean intensity (here, between 5% and 80% of the volumetric dynamic range), which excludes the large, near-uniform bright and dark regions (corresponding to embedding resin or missing 3D data) and concentrates the analysis on cellular material. Second, and more importantly, the feature space of grayscale textures is smoother and more continuous than that of the binary stereom’s binary dataset. Because grayscale subvolumes frequently contain mixtures of different structures, their texture descriptors form a relatively continuous distribution rather than well-separated clusters. We therefore used a Bayesian Gaussian mixture model (BGMM), which represents this distribution as a mixture of overlapping components and estimates the probability of each subvolume belonging to each component. We initialized the BGMM with nine components, allowing the model to suppress components not supported by the data. The most probable component was used to assign a label to each subvolume, providing automatically generated training labels and probabilities for the random-forest classifier. The BGMM was fitted to rotation-invariant harmonic amplitudes, while the random-forest classifier was trained on the amplitudes concatenated with bispectrum invariants to retain additional information on the angular organization of the texture. The trained model was used to infer the labels on a grid (spacing of 15 voxels) and the sparse predictions were upsampled by distance-weighted k-nearest-neighbors. The resulting annotation, extracted from a benchmark run (see next section 3.3) is presented in Figure 6B,C and delineates a spatially coherent cubic-membrane domain from the rest of the cell. The annotation of the AMC network forms a connected domain whose boundaries follow those visible in the raw slices, while neighboring cytoplasmic and organellar regions are assigned to separate classes on the basis of their distinct spectral signatures. Because the cubic membranes possess a characteristic, quasi-periodic 3D order, they produce a structured FT modulus that is readily distinguished from the diffuse, low-anisotropy spectra of more amorphous cytoplasm, and this is what makes them separable even in the absence of any prior shape assignment or hand-drawn label (see Fig S2).

### 3.3 Performances, scalability and run-to-run stability

Unlike supervised voxel-classification approaches based on dense filter banks, the proposed workflow computes compact descriptors for sampled subvolumes and interpolates their predicted texture labels into a dense annotation. This strategy enables the analysis of volumes of around 1500^3^ voxels in under an hour on workstation hardware.

We validated the algorithm against known ground truth using a synthetic volume of 1000^3^ voxels containing eight quasiperiodic textures with one-, two-, or three-dimensional directional organization (Fig. 7). Three pairs were constructed to differ only by rigid 3D rotation, defining eight orientation-sensitive and five rotation-invariant classes. Texture domains were separated by smoothly mixed transitions generated by Gaussian blending (σ = 25 voxels, Fig. 7B, top left). The FRESH3D vectors cluster naturally in the embedding space (Fig. S3). Therefore, both representations recovered the expected classes (Fig. 7 D,F) with near-perfect agreement in regions with low texture mixing (adjusted Rand index, ARI = 0.9996 and 0.9992 for orientation-sensitive and rotation-invariant analysis, respectively, see SI for details). Across the full volume, including mixed boundaries, agreement remained high (ARI = 0.9063 and 0.9260, respectively). These results confirm the expected behavior of FRESH3D vectors under controlled conditions, with near-perfect discrimination of the constructed textures away from mixed interfaces and the intended grouping of rotationally equivalent patterns.

**Fig. 7:**
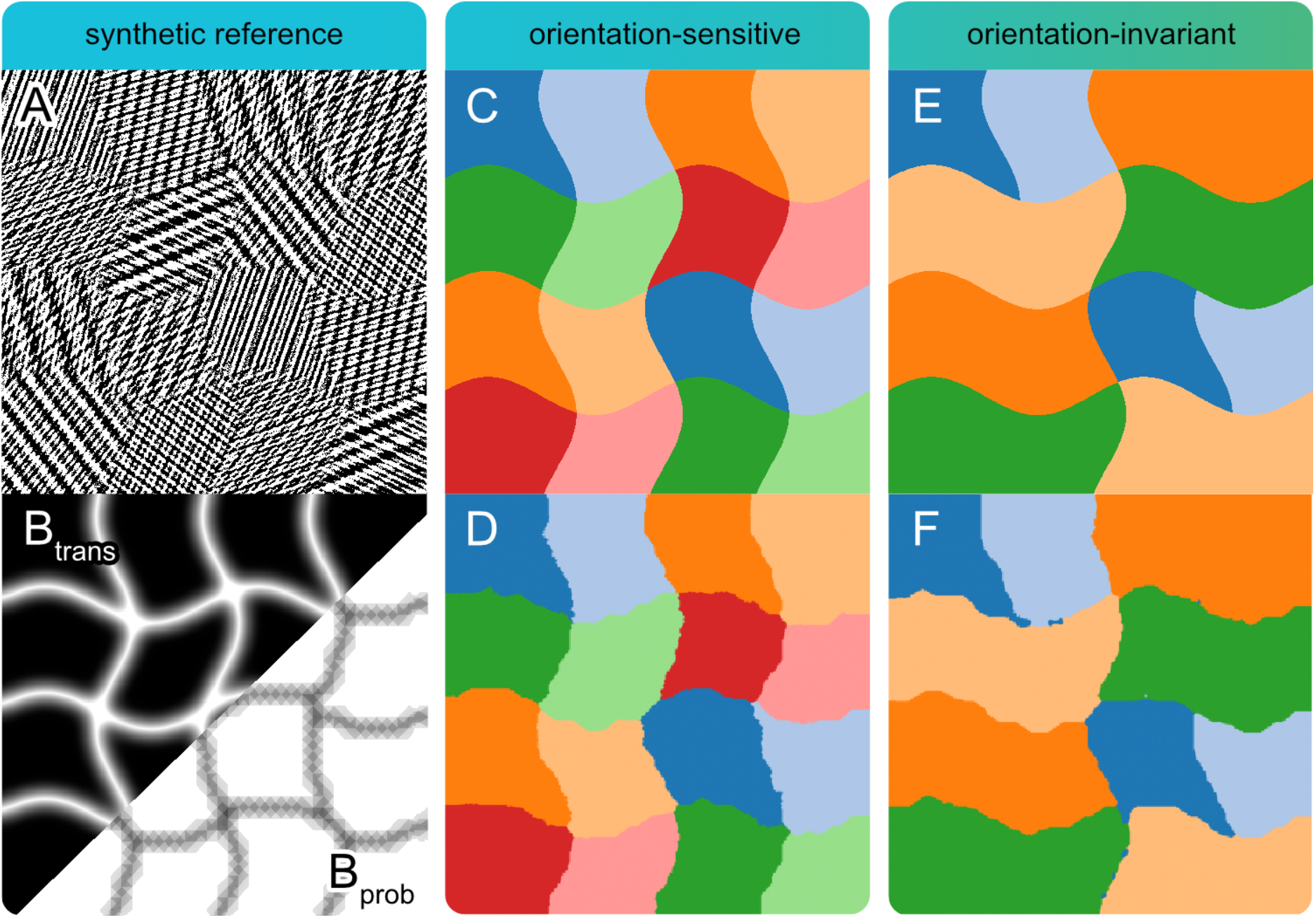
Validation of orientation-sensitive and rotation-invariant texture annotation using synthetic data. (A) Representative central section of a synthetic binary volume of a 1000^3^ voxels containing eight quasiperiodic texture classes with different characteristic spatial frequencies and directional organization. (B) Comparison between the transition map of the synthetic model (upper-left triangle), indicating the degree of mixing between adjacent textures, and the label-assignment probability obtained from k-nearest-neighbors (KNN) upscaling (lower-right triangle). Bright regions in the transition map correspond to stronger texture mixing, whereas bright regions in the probability map indicate greater confidence in the assigned texture label. The complementary patterns show that prediction confidence is generally lower near deliberately mixed interfaces. (C,D) Ground-truth texture classes and corresponding annotation using the orientation-sensitive descriptor. (E,F) Ground-truth classes and results of the annotation using the rotation-invariant descriptor. Three pairs of textures were constructed to differ only by rigid 3D rotation, reducing the expected number of classes from eight to five in the invariant representation. Differences between predictions and ground truth occur predominantly in the deliberately mixed transition regions.

To assess the algorithm’s reproducibility, the full pipeline was repeated 20 times (10 times in orientation sensitive and 10 times in rotation invariant way) for the binary dataset and 20 times in the rotation invariant way for the grayscale dataset, changing only the global random seed between runs. This reseeds every stochastic stage, i.e. the random sampling of training subvolumes, the UMAP embedding, the random-forest classifier and, for the grayscale data, the Bayesian Gaussian mixture model, while the other deterministic steps are not affected. Agreement between runs therefore reflects the robustness of the recovered domains to sampling and to the non-deterministic parts of the pipeline (rather than the correctness of the annotation) and was scored with the adjusted Rand index (see SI for details).

For the binary stereom the workflow is highly reproducible: across the 10 runs the segmentation is essentially unchanged, with average ARI = 0.91 in the orientation-sensitive mode and 0.93 in the rotation-invariant mode. The recovered domains, their spatial extent and their boundaries are thus stable to reseeding, quantitatively supporting the qualitative observation that the annotation is spatially coherent and carries little label noise.

The grayscale dataset showed greater run-to-run variability. Across 20 independent runs initialized with nine BGMM components, 16 yielded eight effective texture classes and four retained nine. Pairwise ARI analysis of the 16 eight-class annotations revealed two recurrent groups of solutions, each internally more consistent than the full ensemble (mean within-group ARI ≈ 0.85, compared with an overall mean among the 16 eight-class runs of 0.78). Thus, part of the variability reflects alternative, reproducible partitions of the continuous grayscale texture space rather than random fluctuations in individual labels. Class-wise agreement was heterogeneous: mean Jaccard overlap was 0.96 for resin background, 0.88 for the nucleus, 0.83 for mitochondria and other electron-dense regions, and 0.81 for the cubic-membrane domain. Despite this variability, for a selected annotation group (see SI for details), voxels assigned to the cubic-membrane class in at least 80% of runs occupied approximately 87% of the membrane region defined by majority voting (assignment in at least 50% of runs). This substantial consensus core indicates that the membrane domain is reproducibly identified, whereas disagreement is concentrated near its boundaries (Fig. S4).

## 4. Discussion

### General considerations

The workflow presented here addresses a common but often overlooked problem in volumetric bioimaging: annotating structures defined by their local 3D organization. This distinction is relevant across biological materials, tissues, and cellular ultrastructure, where spatial arrangements of pores, fibers, layers, or networks may be more informative than individual objects. FRESH3D combines a physically interpretable description of these patterns with substantial data compression, enabling the analysis of large volumes using standard machine-learning tools and modest computational resources. Unlike features learned implicitly by end-to-end models, the radial–spherical harmonic coefficients can be related directly to characteristic length scales and directional organization. The descriptor can be integrated with different dimensionality-reduction, clustering, classification, and interpolation methods, allowing the workflow to be adapted to different datasets and scientific questions. In particular, orientation can either be retained as a distinguishing feature or discarded through rotation-invariant representations, depending on whether directionality is meaningful. This also facilitates comparisons between specimens that cannot be aligned to a common reference frame. Finally, the successful analysis of both binary and grayscale volumes demonstrates that the representation is not restricted to pre-segmented or thresholded data, extending its applicability to complex cellular ultrastructure and other imaging modalities.

### Limitations

First, the method is not parameter-free: subvolume size *S*, the radial and angular truncation of the expansion, the dimensionality-reduction and clustering parameters, and the stride of the dense sampling grid all influence the outcome. This is not unique to our approach, and reflects the scale-dependent nature of texture classes, but it makes transparent parameter reporting and sensitivity analysis essential, a requirement the software implementation was designed to meet.

Second, validating texture-based annotation presents particular challenges. For complex biological textures, to the best of our knowledge, there are no annotated datasets available and generating voxel-wise ground truth through manual annotation would be prohibitively time-consuming and often ambiguous at class boundaries. Our synthetic benchmark provides unambiguous ground truth and confirms the expected behavior of FRESH3D under controlled conditions, although the constructed textures are deliberately well suited to its spectral representation. Rather than attempting to reproduce the full structural complexity and continuous variability of biological specimens in an artificial model, we therefore complement this benchmark with applications to real biological volumes, where such complexity is naturally present and can showcase the full potential of the proposed approach.

In the absence of unambiguous ground truth, run-to-run stability provides an additional measure of the reproducibility of the recovered texture domains and robustness of the algorithm, although it cannot be interpreted as supervised segmentation accuracy. The contrasting results obtained for the two biological datasets are informative: the stereom, which is characterized by specific correlation distances, produces relatively well-separated descriptor populations and highly reproducible annotations, whereas the grayscale FIB-SEM data yield a more continuous descriptor space and greater run-to-run variability. In the latter case, repeated analyses show alternative but recurring texture partitions and spatially stable regions within a given partition. Thus, stability analysis can complement biological interpretation by identifying reproducible texture domains while revealing those regions where the annotation depends more strongly on the stochastic steps of the workflow.

Third, the method is best suited to data in which local structure produces distinct features in the FT modulus. Weakly structured textures or substantial noise can make classification less reliable. Grayscale data present additional challenges: large intensity variations can interfere with the selection of informative subvolumes, while textural features extending for only a few voxels produce continuous descriptor distributions that are less amenable to conventional clustering. These issues can be mitigated through intensity normalization or local contrast correction and, where appropriate, using probabilistic mixture modeling. Binarization may also improve spectral contrast and provide a natural criterion for excluding uninformative subvolumes, but should only be applied when thresholding preserves the structural information of interest.

These limitations point naturally to future work: automated choice of the pipeline’s parameters, multiscale annotation (by varying the subvolume size *S*), automated stability scoring and, maybe even more importantly, integration of the descriptor within existing object-based segmentation tools or advanced machine learning approaches, so that texture-defined and boundary-defined structures can be annotated more efficiently within a single tool.

## 5. Conclusions

The workflow presented here offers an attractive route to annotating large volumetric datasets whose regions of interest are defined by local 3D texture rather than by object boundaries. It requires no voxel-wise hand-labelled training set, although expert input remains important for parameter choice and class interpretation, while remaining fully interpretable and capable of running on workstation-class or even laptop hardware. We anticipate applications across both volumetric bioimaging and materials science. In biological materials, it can spatially annotate the distinct structural motifs of bone and other lightweight skeletal elements, the photonic architectures underlying structural color, transport systems such as canaliculi, cuticular pore canals, or plant xylem. In cell biology, it can annotate, or be integrated into existing tools to annotate, subcellular organelles and membrane systems with characteristic textures, such as Golgi, mitochondria, or cubic membranes systems in developmental processes^67^ or diseased cells and tissue, such as virus-induced remodeling of cytoplasmic membranes^68,69^. More broadly, because the descriptor is compact and comparable across specimens, it enables analysis and rapid comparison of large datasets^56^, helping to streamline taxonomic, evolutionary, mechanical, and transport/diffusion studies. We expect that the combination of physical interpretability, modularity, and modest computational cost will make this workflow a practical addition to the toolbox for studying structurally complex materials, biological tissues, and cellular architectures. To support reuse and FAIR data principles, the implementation, example datasets and the Python API (FRESH3DSeg) used to generate the results, are made openly available at Zenodo at [10.5281/zenodo.24058209].

## Acknowledgments

The authors greatly acknowledge the Synchrotron SOLEIL for provision of synchrotron radiation facilities, and we would like to give thanks for assistance in using beamline ANATOMIX (proposal no. 99200043 and 20200811). ANATOMIX is an Equipment of Excellence (EQUIPEX) funded by the Investments for the Future program of the French National Research Agency (ANR), project NanoimagesX, grant no. ANR-11-EQPX-0031. L.C., R.W. and L.B. acknowledge support from BiGmax, the Max Planck Society’s Research Network on Data-Driven Materials Science. R.W. thanks the Max Planck Queensland Centre for the Materials Science of Extracellular Matrices for support. The authors acknowledge Ursula Lüthi for technical assistance, Andres Kaech for scientific support, and Yael Politi and Peter Fratzl for valuable feedback and institutional support. FIB-SEM was performed with equipment from the Center for Microscopy and Image Analysis, University of Zurich.

## Authors Contributions

L.B., R.W., L.C., and R.S. conceived the study. L.B. developed the conceptual and mathematical framework of the FRESH3D descriptor. L.C. and L.B. designed and implemented the texture-annotation workflow. A.N. optimized the numerical implementation of the mathematical framework and developed the FRESH3Dseg Python API. L.B. designed and performed the computational analyses and validation. R.S. provided the sea urchin stereom dataset. J.M.M., L.B. and U.F.G. conceived the collaboration for analyzing adenovirus infected cells, J.M.M. provided EM sample preparation, processing and imaging, D.O., C.B. performed wet lab infection experiments, and U.F.G. contributed biological data interpretation and text editing. L.B. and R.S. prepared the figures. L.C., L.B., A.N. and R.W. wrote the original manuscript draft. All authors reviewed and edited the manuscript and approved the final version. L.B. and R.W. supervised the project and acquired funding.

## References

(1) Barthelat, F.; Yin, Z.; Buehler, M. J. Structure and Mechanics of Interfaces in Biological Materials. Nat Rev Mater 2016, 1 (4), 16007. 10.1038/natrevmats.2016.7

(2) Fratzl, P.; Weinkamer, R. Nature’s Hierarchical Materials. Progress in Materials Science 2007, 52 (8), 1263–1334. 10.1016/j.pmatsci.2007.06.001

(3) Eder, M.; Amini, S.; Fratzl, P. Biological Composites—Complex Structures for Functional Diversity. Science 2018, 362 (6414), 543–547. 10.1126/science.aat8297

(4) Jehle, F.; Priemel, T.; Strauss, M.; Fratzl, P.; Bertinetti, L.; Harrington, M. J. Collagen Pentablock Copolymers Form Smectic Liquid Crystals as Precursors for Mussel Byssus Fabrication. ACS Nano 2021, 15 (4), 6829–6838. 10.1021/acsnano.0c10457

(5) Robin, M.; Djediat, C.; Bardouil, A.; Baccile, N.; Chareyron, C.; Zizak, I.; Fratzl, P.; Selmane, M.; Haye, B.; Genois, I.; Krafft, J.; Costentin, G.; Azaïs, T.; Artzner, F.; Giraud-Guille, M.; Zaslansky, P.; Nassif, N. Acidic Osteoid Templates the Plywood Structure of Bone Tissue. Advanced Science 2024, 11 (9), 2304454. 10.1002/advs.202304454

(6) Kelley, F. M.; Favetta, B.; Regy, R. M.; Mittal, J.; Schuster, B. S. Amphiphilic Proteins Coassemble into Multiphasic Condensates and Act as Biomolecular Surfactants. Proceedings of the National Academy of Sciences 2021, 118 (51), e2109967118. 10.1073/pnas.2109967118

(7) Pöge, M.; Mahamid, J.; Imanishi, S. S.; Plitzko, J. M.; Palczewski, K.; Baumeister, W. Determinants Shaping the Nanoscale Architecture of the Mouse Rod Outer Segment. eLife 2021, 10, e72817. 10.7554/eLife.72817

(8) Dekker, J. P.; Boekema, E. J. Supramolecular Organization of Thylakoid Membrane Proteins in Green Plants. Biochimica et Biophysica Acta (BBA) -Bioenergetics 2005, 1706 (1–2), 12–39. 10.1016/j.bbabio.2004.09.009

(9) Kumar, S.; Tan, S.; Zheng, L.; Kochmann, D. M. Inverse-Designed Spinodoid Metamaterials. npj Comput Mater 2020, 6 (1), 73. 10.1038/s41524-020-0341-6

(10) Noh, H.; Liew, S. F.; Saranathan, V.; Mochrie, S. G. J.; Prum, R. O.; Dufresne, E. R.; Cao, H. How Noniridescent Colors Are Generated by Quasi-ordered Structures of Bird Feathers. Advanced Materials 2010, 22 (26–27), 2871–2880. 10.1002/adma.200903699

(11) Chang, Y.; Ogawa, Y.; Jacucci, G.; Onelli, O. D.; Tseng, H.-Y.; Vignolini, S. Hereditary Character of Photonics Structure in Pachyrhynchus Sarcitis Weevils: Color Changes via One Generation Hybridization. Advanced Optical Materials 2020, 8 (15), 2000432. 10.1002/adom.202000432

(12) Parisotto, A.; Steiner, U.; Cabras, A. A.; Van Dam, M. H.; Wilts, B. D. *Pachyrhynchus* Weevils Use 3D Photonic Crystals with Varying Degrees of Order to Create Diverse and Brilliant Displays. Small 2022, 18 (20), 2200592. 10.1002/smll.202200592

(13) Thompson, D. W. On Growth and Form, The complete revised edition.; Dover Publications: New York, 1992.

(14) Claro, P. I. C.; Borges, E. P. B. S.; Schleder, G. R.; Archilha, N. L.; Pinto, A.; Carvalho, M.; Driemeier, C. E.; Fazzio, A.; Gouveia, R. F. From Micro- to Nano- and Time-Resolved x-Ray Computed Tomography: Bio-Based Applications, Synchrotron Capabilities, and Data-Driven Processing. Applied Physics Reviews 2023, 10 (2), 021302. 10.1063/5.0129324

(15) Peddie, C. J.; Genoud, C.; Kreshuk, A.; Meechan, K.; Micheva, K. D.; Narayan, K.; Pape, C.; Parton, R. G.; Schieber, N. L.; Schwab, Y.; Titze, B.; Verkade, P.; Weigel, A.; Collinson, L. M. Volume Electron Microscopy. Nat Rev Methods Primers 2022, 2 (1), 51. 10.1038/s43586-022-00131-9

(16) Wacker, I.; Spomer, W.; Hofmann, A.; Thaler, M.; Hillmer, S.; Gengenbach, U.; Schröder, R. R. Hierarchical Imaging: A New Concept for Targeted Imaging of Large Volumes from Cells to Tissues. BMC Cell Biol 2016, 17 (1), 38. 10.1186/s12860-016-0122-8

(17) McCafferty, C. L.; Klumpe, S.; Amaro, R. E.; Kukulski, W.; Collinson, L.; Engel, B. D. Integrating Cellular Electron Microscopy with Multimodal Data to Explore Biology across Space and Time. Cell 2024, 187 (3), 563–584. 10.1016/j.cell.2024.01.005

(18) Diosdi, A.; Theis, F. J.; Horvath, P. Towards 3D-Oid Models That Integrate Molecular, Morphological and Spatial Cellular Features. Nat Rev Mol Cell Biol 2026. 10.1038/s41580-026-01025-4

(19) Xu, C. S.; Pang, S.; Shtengel, G.; Müller, A.; Ritter, A. T.; Hoffman, H. K.; Takemura, S.; Lu, Z.; Pasolli, H. A.; Iyer, N.; Chung, J.; Bennett, D.; Weigel, A. V.; Freeman, M.; van Engelenburg, S. B.; Walther, T. C.; Farese, R. V.; Lippincott-Schwartz, J.; Mellman, I.; Solimena, M.; Hess, H. F. An Open-Access Volume Electron Microscopy Atlas of Whole Cells and Tissues | Nature. *Nature* 2021, 599 (7883), 147–151. 10.1038/s41586-021-03992-4

(20) Shapson-Coe, A.; Januszewski, M.; Berger, D. R.; Pope, A.; Wu, Y.; Blakely, T.; Schalek, R. L.; Li, P. H.; Wang, S.; Maitin-Shepard, J.; Karlupia, N.; Dorkenwald, S.; Sjostedt, E.; Leavitt, L.; Lee, D.; Troidl, J.; Collman, F.; Bailey, L.; Fitzmaurice, A.; Kar, R.; Field, B.; Wu, H.; Wagner-Carena, J.; Aley, D.; Lau, J.; Lin, Z.; Wei, D.; Pfister, H.; Peleg, A.; Jain, V.; Lichtman, J. W. A Petavoxel Fragment of Human Cerebral Cortex Reconstructed at Nanoscale Resolution. Science 2024, 384 (6696), eadk4858. 10.1126/science.adk4858

(21) Dorkenwald, S.; Matsliah, A.; Sterling, A. R.; Schlegel, P.; Yu, S.; McKellar, C. E.; Lin, A.; Costa, M.; Eichler, K.; Yin, Y.; Silversmith, W.; Schneider-Mizell, C.; Jordan, C. S.; Brittain, D.; Halageri, A.; Kuehner, K.; Ogedengbe, O.; Morey, R.; Gager, J.; Kruk, K.; Perlman, E.; Yang, R.; Deutsch, D.; Bland, D.; Sorek, M.; Lu, R.; Macrina, T.; Lee, K.; Bae, J. A.; Mu, S.; Nehoran, B.; Mitchell, E.; Popovych, S.; Wu, J.; Jia, Z.; Castro, M. A.; Kemnitz, N.; Ih, D.; Bates, A. S.; Eckstein, N.; Funke, J.; Collman, F.; Bock, D. D.; Jefferis, G. S. X. E.; Seung, H. S.; Murthy, M.; The FlyWire Consortium; Lenizo, Z.; Burke, A. T.; Willie, K. P.; Serafetinidis, N.; Hadjerol, N.; Willie, R.; Silverman, B.; Ocho, J. A.; Bañez, J.; Candilada, R. A.; Kristiansen, A.; Panes, N.; Yadav, A.; Tancontian, R.; Serona, S.; Dolorosa, J. I.; Vinson, K. J.; Garner, D.; Salem, R.; Dagohoy, A.; Skelton, J.; Lopez, M.; Capdevila, L. S.; Badalamente, G.; Stocks, T.; Pandey, A.; Akiatan, D. J.; Hebditch, J.; David, C.; Sapkal, D.; Monungolh, S. M.; Sane, V.; Pielago, M. L.; Albero, M.; Laude, J.; Dos Santos, M.; Vohra, Z.; Wang, K.; Gogo, A. M.; Kind, E.; Mandahay, A. J.; Martinez, C.; Asis, J. D.; Nair, C.; Patel, D.; Manaytay, M.; Tamimi, I. F. M.; Lim, C. A.; Ampo, P. L.; Pantujan, M. D.; Javier, A.; Bautista, D.; Rana, R.; Seguido, J.; Parmar, B.; Saguimpa, J. C.; Moore, M.; Pleijzier, M. W.; Larson, M.; Hsu, J.; Joshi, I.; Kakadiya, D.; Braun, A.; Pilapil, C.; Gkantia, M.; Parmar, K.; Vanderbeck, Q.; Salgarella, I.; Dunne, C.; Munnelly, E.; Kang, C. H.; Lörsch, L.; Lee, J.; Kmecova, L.; Sancer, G.; Baker, C.; Joroff, J.; Calle, S.; Patel, Y.; Sato, O.; Fang, S.; Salocot, J.; Salman, F.; Molina-Obando, S.; Brooks, P.; Bui, M.; Lichtenberger, M.; Tamboboy, E.; Molloy, K.; Santana-Cruz, A. E.; Hernandez, A.; Yu, S.; Diwan, A.; Patel, M.; Aiken, T. R.; Morejohn, S.; Koskela, S.; Yang, T.; Lehmann, D.; Chojetzki, J.; Sisodiya, S.; Koolman, S.; Shiu, P. K.; Cho, S.; Bast, A.; Reicher, B.; Blanquart, M.; Houghton, L.; Choi, H.; Ioannidou, M.; Collie, M.; Eckhardt, J.; Gorko, B.; Guo, L.; Zheng, Z.; Poh, A.; Lin, M.; Taisz, I.; Murfin, W.; Díez, Á. S.; Reinhard, N.; Gibb, P.; Patel, N.; Kumar, S.; Yun, M.; Wang, M.; Jones, D.; Encarnacion-Rivera, L.; Oswald, A.; Jadia, A.; Erginkaya, M.; Drummond, N.; Walter, L.; Tastekin, I.; Zhong, X.; Mabuchi, Y.; Figueroa Santiago, F. J.; Verma, U.; Byrne, N.; Kunze, E.; Crahan, T.; Margossian, R.; Kim, H.; Georgiev, I.; Szorenyi, F.; Adachi, A.; Bargeron, B.; Stürner, T.; Demarest, D.; Gür, B.; Becker, A. N.; Turnbull, R.; Morren, A.; Sandoval, A.; Moreno-Sanchez, A.; Pacheco, D. A.; Samara, E.; Croke, H.; Thomson, A.; Laughland, C.; Dutta, S. B.; De Antón, P. G. A.; Huang, B.; Pujols, P.; Haber, I.; González-Segarra, A.; Choe, D. T.; Lukyanova, V.; Mancini, N.; Liu, Z.; Okubo, T.; Flynn, M. A.; Vitelli, G.; Laturney, M.; Li, F.; Cao, S.; Manyari-Diaz, C.; Yim, H.; Duc Le, A.; Maier, K.; Yu, S.; Nam, Y.; Bąba, D.; Abusaif, A.; Francis, A.; Gayk, J.; Huntress, S. S.; Barajas, R.; Kim, M.; Cui, X.; Sterne, G. R.; Li, A.; Park, K.; Dempsey, G.; Mathew, A.; Kim, J.; Kim, T.; Wu, G.; Dhawan, S.; Brotas, M.; Zhang, C.; Bailey, S.; Del Toro, A.; Yang, R.; Gerhard, S.; Champion, A.; Anderson, D. J.; Behnia, R.; Bidaye, S. S.; Borst, A.; Chiappe, E.; Colodner, K. J.; Dacks, A.; Dickson, B.; Garcia, D.; Hampel, S.; Hartenstein, V.; Hassan, B.; Helfrich-Forster, C.; Huetteroth, W.; Kim, J.; Kim, S. S.; Kim, Y.-J.; Kwon, J. Y.; Lee, W.-C.; Linneweber, G. A.; Maimon, G.; Mann, R.; Noselli, S.; Pankratz, M.; Prieto-Godino, L.; Read, J.; Reiser, M.; Von Reyn, K.; Ribeiro, C.; Scott, K.; Seeds, A. M.; Selcho, M.; Silies, M.; Simpson, J.; Waddell, S.; Wernet, M. F.; Wilson, R. I.; Wolf, F. W.; Yao, Z.; Yapici, N.; Zandawala, M. Neuronal Wiring Diagram of an Adult Brain. Nature 2024, 634 (8032), 124–138. 10.1038/s41586-024-07558-y

(22) Smith, A. B. Stereom Microstructure of the Echinoid Test. In Special papers in palaeontology; Palaeontological Association, 1980; Vol. 25, pp 1–81.

(23) Carnevali, M. D. C.; Bonasoro, F.; Melone, G. Microstructure and Mechanical Design in the Lantern Ossicles of the Regular Sea-urchin Paracentrotus Lividusi A Scanning Electron Microscope Study. Bollettino di zoologia 1991, 58 (1), 1–42. 10.1080/11250009109355726

(24) Witte, R.; Andriasyan, V.; Georgi, F.; Yakimovich, A.; Greber, U. F. Concepts in Light Microscopy of Viruses. Viruses 2018, 10 (4), 202. 10.3390/v10040202

(25) Fawcett, D. W. The Cell, 2d ed.; W. B. Saunders Co: Philadelphia, 1981; Vol. 1.

(26) Sabatini, D. D. George Palade 1912–2008. Nat Cell Biol 2008, 10 (12), 1374–1374. 10.1038/ncb1208-1374

(27) Wilkinson, M. D.; Dumontier, M.; Aalbersberg, Ij. J.; Appleton, G.; Axton, M.; Baak, A.; Blomberg, N.; Boiten, J.-W.; Da Silva Santos, L. B.; Bourne, P. E.; Bouwman, J.; Brookes, A. J.; Clark, T.; Crosas, M.; Dillo, I.; Dumon, O.; Edmunds, S.; Evelo, C. T.; Finkers, R.; Gonzalez-Beltran, A.; Gray, A. J. G.; Groth, P.; Goble, C.; Grethe, J. S.; Heringa, J.; ’T Hoen, P. A. C.; Hooft, R.; Kuhn, T.; Kok, R.; Kok, J.; Lusher, S. J.; Martone, M. E.; Mons, A.; Packer, A. L.; Persson, B.; Rocca-Serra, P.; Roos, M.; Van Schaik, R.; Sansone, S.-A.; Schultes, E.; Sengstag, T.; Slater, T.; Strawn, G.; Swertz, M. A.; Thompson, M.; Van Der Lei, J.; Van Mulligen, E.; Velterop, J.; Waagmeester, A.; Wittenburg, P.; Wolstencroft, K.; Zhao, J.; Mons, B. The FAIR Guiding Principles for Scientific Data Management and Stewardship. Sci Data 2016, 3 (1), 160018. 10.1038/sdata.2016.18

(28) Conrad, R.; Narayan, K. Instance Segmentation of Mitochondria in Electron Microscopy Images with a Generalist Deep Learning Model; preprint; Cell Biology, 2022. 10.1101/2022.03.17.484806

(29) Stringer, C.; Wang, T.; Michaelos, M.; Pachitariu, M. Cellpose: A Generalist Algorithm for Cellular Segmentation | Nature Methods. Nature Methods 2021, 18 (1), 100–106. 10.1038/s41592-020-01018-x

(30) Pachitariu, M.; Stringer, C. Cellpose 2.0: How to Train Your Own Model | Nature Methods. Nature Methods 2022, 19 (12), 1634–1641. 10.1038/s41592-022-01663-4

(31) Stringer, C.; Pachitariu, M. Cellpose3: One-Click Image Restoration for Improved Cellular Segmentation | Nature Methods. Nature Methods 2025, 22 (3), 592–599. 10.1038/s41592-025-02595-5

(32) Archit, A.; Freckmann, L.; Nair, S.; Khalid, N.; Hilt, P.; Rajashekar, V.; Freitag, M.; Teuber, C.; Spitzner, M.; Tapia Contreras, C.; Buckley, G.; Von Haaren, S.; Gupta, S.; Grade, M.; Wirth, M.; Schneider, G.; Dengel, A.; Ahmed, S.; Pape, C. Segment Anything for Microscopy. Nat Methods 2025, 22 (3), 579–591. 10.1038/s41592-024-02580-4

(33) Weigert, M.; Schmidt, U.; Haase, R.; Sugawara, K.; Myers, G. Star-Convex Polyhedra for 3D Object Detection and Segmentation in Microscopy. 2020 IEEE Winter Conference on Applications of Computer Vision (WACV) 2020, 00, 3655–3662. 10.1109/wacv45572.2020.9093435

(34) Acree, C.; Krystofiak, E.; Coate, K.; DelGiorno, K.; Winn, N.; Novak, S. W.; Zaganjor, E.; Magnuson, M.; Drigo, R. A. e. QuantEM: An Optimized Platform of Vision Transformer-Based Models for Segmentation and Analysis of Electron Microscopy Data. bioRxiv August 7, 2026, p 2026.08.06.743293. 10.64898/2026.08.06.743293

(35) Petkidis, A.; Andriasyan, V.; Greber, U. F. Machine Learning for Cross-Scale Microscopy of Viruses. Cell Reports Methods 2023, 3 (9), 100557. 10.1016/j.crmeth.2023.100557

(36) Heinrich, L.; Bennett, D.; Ackerman, D.; Park, W.; Bogovic, J.; Eckstein, N.; Petruncio, A.; Clements, J.; Pang, S.; Xu, C. S.; Funke, J.; Korff, W.; Hess, H. F.; Lippincott-Schwartz, J.; Saalfeld, S.; Weigel, A. V.; COSEM Project Team; Ali, R.; Arruda, R.; Bahtra, R.; Nguyen, D. Whole-Cell Organelle Segmentation in Volume Electron Microscopy. Nature 2021, 599 (7883), 141–146. 10.1038/s41586-021-03977-3

(37) Haralick, R. M.; Shanmugam, K.; Dinstein, I. Textural Features for Image Classification. *IEEE Transactions on Systems*, Man, and Cybernetics 1973, SMC-3 (6), 610–621. 10.1109/TSMC.1973.4309314

(38) Jain, A. K.; Farrokhnia, F. Unsupervised Texture Segmentation Using Gabor Filters. In 1990 IEEE International Conference on Systems, Man, and Cybernetics Conference Proceedings; 1990; pp 14–19. 10.1109/ICSMC.1990.142050

(39) Ojala, T.; Pietikainen, M.; Maenpaa, T. Multiresolution Gray-Scale and Rotation Invariant Texture Classification with Local Binary Patterns. IEEE Transactions on Pattern Analysis and Machine Intelligence 2002, 24 (7), 971–987. 10.1109/TPAMI.2002.1017623

(40) Depeursinge, A.; Foncubierta-Rodriguez, A.; Van De Ville, D.; Müller, H. Three-Dimensional Solid Texture Analysis in Biomedical Imaging: Review and Opportunities. Medical Image Analysis 2014, 18 (1), 176–196. 10.1016/j.media.2013.10.005

(41) Berg, S.; Kutra, D.; Kroeger, T.; Straehle, C. N.; Kausler, B. X.; Haubold, C.; Schiegg, M.; Ales, J.; Beier, T.; Rudy, M.; Eren, K.; Cervantes, J. I.; Xu, B.; Beuttenmueller, F.; Wolny, A.; Zhang, C.; Koethe, U.; Hamprecht, F. A.; Kreshuk, A. Ilastik: Interactive Machine Learning for (Bio)Image Analysis. Nat Methods 2019, 16 (12), 1226–1232. 10.1038/s41592-019-0582-9

(42) Fehr, J.; Burkhardt, H. Phase Based 3D Texture Features. In Pattern Recognition; Franke, K., Müller, K.-R., Nickolay, B., Schäfer, R., Eds.; Hutchison, D., Kanade, T., Kittler, J., Kleinberg, J. M., Mattern, F., Mitchell, J. C., Naor, M., Nierstrasz, O., Pandu Rangan, C., Steffen, B., Sudan, M., Terzopoulos, D., Tygar, D., Vardi, M. Y., Weikum, G., Series Eds.; Lecture Notes in Computer Science; Springer Berlin Heidelberg: Berlin, Heidelberg, 2006; Vol. 4174, pp 263–272. 10.1007/11861898_27

(43) Fehr, J.; Burkhardt, H. 3D Rotation Invariant Local Binary Patterns. In 2008 19th International Conference on Pattern Recognition; IEEE: Tampa, FL, USA, 2008; pp 1–4. 10.1109/ICPR.2008.4761098

(44) Frewein, M. P. K.; Mason, J.; Maier, B.; Cölfen, H.; Medjahed, A.; Burghammer, M.; Allain, M.; Grünewald, T. A. Texture Tomography, a Versatile Framework to Study Crystalline Texture in 3D. IUCrJ 2024, 11 (5), 809–820. 10.1107/S2052252524006547

(45) Sainburg, T.; McInnes, L.; Gentner, T. Q. Parametric UMAP Embeddings for Representation and Semisupervised Learning. Neural Computation 2021, 33 (11), 2881–2907. 10.1162/neco_a_01434

(46) McInnes, L.; Healy, J.; Astels, S. Hdbscan: Hierarchical Density Based Clustering. Journal of Open Source Software 2017, 2 (11), 205. 10.21105/joss.00205

(47) Bishop, C. M. Pattern Recognition and Machine Learning; Information Science and Statistics; Springer: New York, NY, 2006; Vol. 4.

(48) Cover, T.; Hart, P. Nearest Neighbor Pattern Classification. IEEE Transactions on Information Theory 1967, 13 (1), 21–27. 10.1109/TIT.1967.1053964

(49) Breiman, L. Random Forests. Machine Learning 2001, 45 (1), 5–32. 10.1023/A:1010933404324

(50) Kazhdan, M.; Funkhouser, T.; Rusinkiewicz, S. Rotation Invariant Spherical Harmonic Representation of 3D Shape Descriptors.

(51) Mak, L.; Grandison, S.; Morris, R. J. An Extension of Spherical Harmonics to Region-Based Rotationally Invariant Descriptors for Molecular Shape Description and Comparison. Journal of Molecular Graphics and Modelling 2008, 26 (7), 1035–1045. 10.1016/j.jmgm.2007.08.009

(52) Carron, J.; Lewis, A. Spherical Bispectrum Expansion and Quadratic Estimators. arXiv 2024. 10.48550/ARXIV.2404.16797

(53) Keuper, J. On Invariance, Equivariance, Correlation and Convolution of Spherical Harmonic Representations for Scalar and Vectorial Data. arXiv July 6, 2023. arXiv.2307.03311

(54) Esteves, C.; Allen-Blanchette, C.; Makadia, A.; Daniilidis, K. Learning SO(3) Equivariant Representations with Spherical CNNs. Int J Comput Vis 2020, 128 (3), 588–600. 10.1007/s11263-019-01220-1

(55) Lee, K. J.; Danhaive, R.; Mueller, C. T. Spherical Harmonic Shape Descriptors of Nodal Force Demands for Quantifying Spatial Truss Connection Complexity. Archit. Struct. Constr. 2022, 2 (1), 145–164. 10.1007/s44150-022-00021-4

(56) Seidel, R.; Handrich, K.; Albéric, M.; Perrin, J.; Joester, D.; Politi, Y.; Bertinetti, L. Comparative Structural Analysis of Stereom Polymorphs in the Sea Urchin Test. Faraday Discuss. 2025. 10.1039/D5FD00033E

(57) Dafni, J. A Biomechanical Model for the Morphogenesis of Regular Echinoid Tests. Paleobiology 1986, 12 (2), 143–160.

(58) Chen, A.; Wang, Z.; Guan, Z.; Wu, J.; Shi, Q. W.; Wang, S.; Shi, Y.; Su, B.; Yan, C.; Wang, Z.; Lu, J. Echinoderm Stereom Gradient Structures Enable Mechanoelectrical Perception. Nature 2026, 651 (8105), 371–376. 10.1038/s41586-026-10164-9

(59) Yang, T.; Jia, Z.; Wu, Z.; Chen, H.; Deng, Z.; Chen, L.; Zhu, Y.; Li, L. High Strength and Damage-Tolerance in Echinoderm Stereom as a Natural Bicontinuous Ceramic Cellular Solid. Nat Commun 2022, 13 (1), 6083. 10.1038/s41467-022-33712-z

(60) Perricone, V.; Cesarano, P.; Mancosu, A.; Asnicar, D.; Bravi, S.; Marmo, F. Echinoid Skeleton: An Insight on the Species-Specific Pattern of the *Paracentrotus Lividus* Plate and Its Microstructural Variability. J. R. Soc. Interface. 2023, 20 (199), 20220673. 10.1098/rsif.2022.0673

(61) Andriasyan, V.; Yakimovich, A.; Petkidis, A.; Georgi, F.; Witte, R.; Puntener, D.; Greber, U. F. Microscopy Deep Learning Predicts Virus Infections and Reveals Mechanics of Lytic-Infected Cells. iScience 2021, 24 (6), 102543. 10.1016/j.isci.2021.102543

(62) Georgi, F.; Andriasyan, V.; Witte, R.; Murer, L.; Hemmi, S.; Yu, L.; Grove, M.; Meili, N.; Kuttler, F.; Yakimovich, A.; Turcatti, G.; Greber, U. F. The FDA-Approved Drug Nelfinavir Inhibits Lytic Cell-Free but Not Cell-Associated Nonlytic Transmission of Human Adenovirus. Antimicrob Agents Chemother 2020, 64 (9), e01002–20. 10.1128/AAC.01002-20

(63) Behnke, H. –Dietmar. Sieve–Element Characters. Nordic Journal of Botany 1981, 1 (3), 381–400. 10.1111/j.1756-1051.1981.tb00706.x

(64) Snapp, E. L.; Hegde, R. S.; Francolini, M.; Lombardo, F.; Colombo, S.; Pedrazzini, E.; Borgese, N.; Lippincott-Schwartz, J. Formation of Stacked ER Cisternae by Low Affinity Protein Interactions. The Journal of Cell Biology 2003, 163 (2), 257–269. 10.1083/jcb.200306020

(65) Gong, F. C.; Giddings, T. H.; Meehl, J. B.; Staehelin, L. A.; Galbraith, D. W. Z-Membranes: Artificial Organelles for Overexpressing Recombinant Integral Membrane Proteins. Proc. Natl. Acad. Sci. U.S.A. 1996, 93 (5), 2219–2223. 10.1073/pnas.93.5.2219

(66) Sandor, A.; Fricker, M. D.; Kriechbaumer, V.; Sweetlove, L. J. IntEResting Structures: Formation and Applications of Organized Smooth Endoplasmic Reticulum in Plant Cells. Plant Physiology 2021, 185 (3), 550–561. 10.1104/pp.20.00719

(67) Chan, C. J.; Heisenberg, C.-P.; Hiiragi, T. Coordination of Morphogenesis and Cell-Fate Specification in Development. Current Biology 2017, 27 (18), R1024–R1035. 10.1016/j.cub.2017.07.010

(68) Wolff, G.; Melia, C. E.; Snijder, E. J.; Bárcena, M. Double-Membrane Vesicles as Platforms for Viral Replication. Trends in Microbiology 2020, 28 (12), 1022–1033. 10.1016/j.tim.2020.05.009

(69) Den Boon, J. A.; Diaz, A.; Ahlquist, P. Cytoplasmic Viral Replication Complexes. Cell Host & Microbe 2010, 8 (1), 77–85. 10.1016/j.chom.2010.06.010

