## Supplementary Info for "Beyond objects: texture-based annotation of volumetric bioimaging data with interpretable 3D descriptors"


#### Supporting Info

##### 1) Input data, notation, and sampling of local subvolumes

The workflow operates on volumetric datasets represented as a 3D scalar field, i.e. arrays of dimensions $(N_z, N_y, N_x)$, with each voxel located at coordinates $X = (i, j, k)$ and assigned a scalar intensity value by an image function $I(X)$. The volumetric dataset can be either a binary or grayscale. Binary datasets are particularly well suited to the present implementation as the labeling can be easily performed only where the volume contains meaningful data. To characterize local 3D texture, the input volume is sampled with cubic subvolumes of edge length of $S$ voxels A subvolume $V^{\alpha}$ anchored at position $X^{\alpha} = (i_{\alpha}, j_{\alpha}, k_{\alpha})$ contains all voxels satisfying

$$i_{\alpha} \leq i < i_{\alpha} + S, j_{\alpha} \leq j < j_{\alpha} + S, k_{\alpha} \leq k < k_{\alpha} + S.$$

This defines the local field of view which is one of the most important parameters of the method because it determines which spatial correlations can be captured by the descriptor. A good starting point for the value of $S$ is to choose it so that the sampled subvolume spans at least about two to three times the largest correlation distance of interest. As an example, for a dataset with structural correlations of order 20 voxels, a subvolume edge length of approximately 5070 voxels should give good results. The training set is generated by sampling subvolumes at random positions throughout the 3D dataset and computing one feature vector per subvolume.

A representative coverage can often be achieved with substantial undersampling, and the number of sampled subvolumes can be on the order of $50\%$-$60\%$ or less of the nominal maximum number $N/S^3$ of non-overlapping subvolumes, where $N = N_x N_y N_z$ is the total number of voxels. However, when a texture is under represented with respect to the majority of the others, an extended sampling (100% or larger) is advisable.

#### 2) Local Fourier representation

For each sampled subvolume, the first stage of feature extraction is the computation of its Fourier representation, specifically of its 3D modulus:

$$P^{\alpha}(q) = |F^{\alpha}|$$

where $F^{\alpha}$ denotes the discrete 3D Fourier transform of subvolume $V^{\alpha}$.

The FT modulus is centrosymmetric by mathematical construction. In analogy of the signal detected in X-ray scattering experiments, it encodes local intensity fluctuations in real space into a frequency-domain representation in which repeating spatial motifs appear as localized signal at characteristic spatial frequencies and directions. The radial distance of a spectral signal from the center is related to the inverse of the corresponding real-space period, while the angular position of that signal captures the directionality of the oscillation or structural anisotropy. The modulus of the FT is invariant under translations of the original subvolume and equivariant under rotation, i.e. if the original subvolume is rotated, the spectrum rotates correspondingly, which makes the representation naturally compatible with spherical analysis and with the construction of orientation-sensitive or rotation-invariant descriptors.

In the current implementation, the Fourier analysis is performed using a periodic-plus-smooth decomposition (PPSD)[1] to reduce edge artifacts due to window boundaries. and the spectrum smoothed with a 3D Gaussian filter to suppress high-frequency noise. Also, it can be cropped to the information limit (i.e. to the largest distance where a signal is observed) to reduce computation time and increase accuracy.

#### 3) Radial–spherical harmonic expansion of the local 3D Fourier Transform modulus

The central feature extraction step of the workflow is the radial–spherical harmonic expansion of the local 3D FT modulus. The motivation is that the FT modulus is naturally defined around a central origin and is well described in spherical coordinates $(r, \theta, \phi)$, where $r$ denotes the distance from the center of the spectrum and $(\theta, \phi)$ denote angular position. In continuum notation, the expansion associated to a subvolume $V^{\alpha}$ can be written as

$$P^{\alpha}(r,\theta,\phi) \approx \sum_{k=0}^{K-1} \sum_{\substack{l=0 \\ l\ even}}^{L} \sum_{m=-l}^{l} c_{klm}^{(\alpha)} R_k(r) Y_{lm}(\theta,\phi),$$

where $R_k(r)$ denotes an orthonormal radial basis function (for example Bessel functions, Slater type orbitals etc…) of index $k$, $Y_{lm}(\theta,\phi)$ is the real spherical harmonic of degree $l$ and order $m$, and $c_{klm}^{(\alpha)}$ are the expansion coefficients associated with subvolume $V^{\alpha}$. The coefficient set $\left\{c_{klm}^{(\alpha)}\right\}$ constitutes the feature vector for that subvolume. It should be noted that, because the FT modulus is centrosymmetric, only even spherical-harmonic degrees need to be retained. In practice, this means that terms with odd $l$ can be omitted because their parity would make the corresponding contribution vanish for an inversion-symmetric signal. This substantially reduces the descriptor dimensionality without loss of relevant information for the present application. In this representation, the truncation parameter $L$ controls angular resolution: low $l$ values capture coarse anisotropy and low-angular-frequency structure, while higher $l$ values capture progressively finer angular detail. The number of radial basis $K$ functions controls how finely spectral variation is resolved as a function of radial frequency. Different radial basis families can be used in the FRESH3D expansion. Bessel or Gabor-like functions provide oscillatory radial profiles with tunable localization, which can be useful when the Fourier modulus contains relatively sharp radial maxima associated with characteristics correlation distances. Gaussian-type and Slater-type orbital functions provide smoother radial envelopes and can represent broad spectral intensity distributions through suitable linear combinations. In all cases, the radial functions are combined with the same spherical-harmonic angular basis and fitted to the discretized Fourier modulus. The appropriate radial family and truncation level depend on the frequency range, spectral complexity, and desired approximation accuracy.

At the continuous level, the spherical harmonics expansion coefficients can be calculated as:

$$c_{klm}^{(\alpha)} = \iiint P^{\alpha}(r,\theta,\phi) R_k(r) Y_{lm}(\theta,\phi) r^2 sin\phi dr d\theta d\phi.$$

In practice, however, the FT modulus is discrete, so this integral is not evaluated directly; instead, the coefficients are obtained by solving the equivalent discrete linear problem:

$$P^{\alpha} \approx \hat{P}^{\alpha} = Bc^{\alpha}$$

Where $P^{\alpha}$ is the array of shape $(N_x, N_y, N_z)$ representing the discrete FT modulus of $V^{\alpha}$, $c^{\alpha}$ are the radial-spherical harmonics coefficients and B are the basis matrix products $R_n(r)Y_{lm}(\theta,\varphi)$ evaluated at the Cartesian voxel coordinates of the 3D FT modulus. The product $Bc^{\alpha}$ represents therefore a truncated expansion of the FT modulus $P^{\alpha}$. The larger is the basis set B, the more accurate the representation of $P^{\alpha}$ will be. If the selected basis set B is exactly orthonormal, the algebraic problem can be solved in simple terms as $c^{\alpha} = B^T P^{\alpha}$ and the coefficients $c^{\alpha}$ are computed by projection. When B is computed on a Cartesian grid, however, is generally not exactly orthonormal. Nevertheless, the coefficients can be computed as $c^{\alpha} = B^{+}P^{\alpha} = (B^{T}B)^{-1}B^{T}P^{\alpha}$ where $B^{+}$ is the pseudo-inverse of $B$. In this case c represents the vector minimizing $\|P^{\alpha} - Bc^{\alpha}\|_2^2$.

#### 4) Computational details

The results were generated using the FRESH3DSeg python API available in zenodo (DOI: 10.5281/zenodo.24058209).

Binary dataset:

Orientation-sensitive segmentation.

The training dataset consisted of 10,000 sub-volumes (size = 71x71x71 voxels) randomly extracted from the binary dataset. Only sub-volumes with average intensities between 35% and 92% were considered, as these values are the minimum and maximum solid fraction measured in a previous work[2]. For each sub-volume, the modulus of the Fourier transform was computed using the periodic-plus-smooth approach. A gaussian filter with standard deviation for the kernel of 0.7 pixels was applied to mitigate the noise in the Fourier transform. The 3D FT modulus were then trimmed to 42% of their original size and expanded in spherical harmonics with a bandwidth (or maximum angular momentum, L) of 8 and using the first 8 Bessel radial functions, resulting in a orientation-sensitive feature vector of 360 coefficients. Furthermore, for each feature vector, both the amplitude and bispectrum at each radial and angular level (rotation invariant feature vectors) were computed. The final augmented orientation-sensitive feature vector was obtained by concatenating the raw FRESH3D coefficient vector with the corresponding amplitude and bispectrum invariant features. Because the raw coefficients were retained, this augmented descriptor remained orientation-sensitive. This set of feature vectors was pre-processed by quantile standardization across the feature axis (i.e. each feature was normalized over the different vectors). These were further reduced in dimensionality using the UMAP (Uniform Manifold Approximation and Projection) library[3] (n_neighbors=15, min_dist=0, n_components=5). The lower dimensional representation of the data (UMAP embeddings) of the standardized feature vectors were clustered into 7 different labels using HDBSCAN[4] (min_cluster_size = 150). The concatenated feature vectors for each sub-volume were then used to train a random forest classification model (scikit-learn) using the HDBSCAN labels with assigned probability larger than 0.8 as target (n_estimators=500, max_depth=10, class_weight='balanced'). Afterwards, a set of around 110,000 feature vectors were calculated from as many sub-volumes sampled on a grid with a stride of 25 voxels per direction and subjected to the same constrain in terms of intensity. As already done for the feature vectors computed from random coordinates volumes, these vectors were used to compute the amplitude and bispectrum rotation-invariants and were concatenated to the original, orientation-sensitive, vector. Each of them was then classified using the trained random forest model. The set of subvolumes coordinates and corresponding labels represents a sparse annotation of the dataset. From this, a dense annotation was computed with a simple KNeighbors classifier (scikit-learn) selecting only those sub-volumes for which the random forest probability for the label prediction was larger than 0.8.

Rotation-invariant segmentation.

For the rotationally invariant segmentation, the pipeline was essentially the same, except that, as feature vector, the amplitude of the spherical harmonics at each radial and angular level was used. The UMAP parameters were kept the same and the HDBSCAN was run with min_cluster_size = 400 and cluster_selection_method=’leaf’.

Grayscale dataset:

The training dataset consisted of about 4000 sub-volumes (size = 71x71x71 voxels) randomly extracted from the dataset. To exclude large bright portion of the images (corresponding to embedding resin only), only sub-volumes with average intensities between 5% and 80% of the stack histogram were considered. For each sub-volume, the modulus of the Fourier transform was computed using the periodic-plus-smooth approach and gaussian filtered with a standard deviation for the kernel of 0.65 pixels was applied to mitigate the noise in the Fourier transform. The 3D FT moduli were then cropped to 60% of their original size and expanded in spherical harmonics with a bandwidth (or maximum angular momentum, L) of 8 and using the first 8 Gaussian-type orbitals (GTO) radial functions. In this case the rotationally invariant feature vectors were computed as the norm of the feature vectors at each radial and L level. The set of rotationally invariant feature vectors were subjected to a Bayesian gaussian mixture modelling (scikit-learn) with the following parameters: n_components=9, init_params='k-means++', n_init=256 and max_iter=9000. This extracted 8-9 components and the corresponding probability for the feature vector to belong to each of the components. For each vector, the component with the maximum probability was chosen as a label. Afterwards, a set of around 100,000 feature vectors were calculated from as many sub-volumes sampled on a grid with a stride of 15 voxels per direction and subjected to the same constrain in terms of intensity. A set of rotationally invariant feature vectors were built concatenating the amplitude and the bispectrum of the raw FRESH3D vectors and each of them was classified using the random forest model using the mixture model labels as a target. Only vectors classified with an associated probability larger than 0.85 were used to train the model. The set of sub-volumes coordinates and corresponding labels represents a sparse annotation of the dataset. From this, a dense annotation was computed with a simple KNeighbors classifier (scikit-learn) selecting only those sub-volumes for which the random forest probability for the label prediction was larger than 0.8.

#### 5) Algorithm performances and stability:

##### *Benchmarking against synthetic model*

For the synthetic benchmark, a 1000 x 1000 x 1000 binary volume was partitioned into large, smoothly warped texture domains with soft transition regions between neighboring classes. Eight quasiperiodic texture types were generated by superposing cosine components with multiple non-harmonically related wavelengths along one or more directions in threedimensional space. One texture contained components along a single direction (class 0), three along two independent directions (classes 1 and 6-7), and the remaining four along three noncoplanar directions, each direction carrying its own set of wavelengths, amplitudes, and phases. Six of the eight textures were organized into three rotational pairs: within each pair (2-3,4-5 and 6-7), all wavelength, amplitude, phase, and internal angular parameters were kept identical, while all direction vectors were transformed by the same rigid three-dimensional rotation. This yielded eight orientation-sensitive ground-truth classes and five rotation-invariant classes, with the three rotational pairs merged in the latter case. Spatial boundaries between texture domains were softened by Gaussian mixing of class-membership fields before texture superposition; additive noise was then applied and the resulting field thresholded to obtain the final binary volume.

For the annotation of the synthetic volumes, the pipeline was run similarly to the binary dataset case, generating a training set of about 4000 sub-volumes (of size 61x61x61) without average intensity thresholding and cropping the FT moduli to 40% of the original sub-volume size. The spherical harmonics expansion was computed with K=6, L=8. UMAP was run with n_neighbors=15, min_dist=0.3, n_components=5 and HDBSCAN with min_cluster_size = 190. The random forest model was trained on labels with assigned probability larger than 0.9 as target and with n_estimators=1000, max_depth=20, class_weight='balanced' and used to classify the enhanced FRESH3D vectors computed on a grid with stride of 25 pixels (about 60000 target vectors). Finally, the dense annotation was computed with the KNeighbors classifier keeping only those sub-volumes for which the random forest probability for the label prediction was larger than 0.1. For the rotationally invariant annotation, the concatenated amplitude and bispectrum vectors (computed at the radial and angular levels), were used. The UMAP embeddings were generated with n_neighbors=5, min_dist=0.1, n_components=3 and

HDBSCAN with min_cluster_size = 365 and cluster_selection_method = 'leaf'. The random forest was trained on labels with assigned probability larger than 0.55 with the same parameters used in the rotation sensitive case and used to predict the labels on the same grid as in the previous case. The KNeighbors classifier was used to upscale the labelling keeping only those sub-volumes for which the random forest probability for the label prediction was larger than 0.6.

Scoring was performed both on low-to-moderate mixing regions (transition-map value=127/255, around 80% of the volume’s voxels) and on the full $10^9$ voxels volume, including mixed transition regions. Predicted labels were matched to ground-truth classes using the Hungarian algorithm, and performance was quantified using adjusted Rand index, matched accuracy, class-wise intersection-over-union, precision, and recall. Because voxels in transition zones were generated from weighted mixtures of adjacent texture fields whereas the reference map assigns a single hard class label, the full-volume evaluation intentionally imposes a stricter and partly ambiguous boundary criterion.

#### FRESH3D SYNTHETIC DATA SCORE

| Transition prob. threshold | 255/255 | | | 127/255 | | |
|---|---|---|---|---|---|---|
| Mode | ARI | HMA | Mean IoU | ARI | HMA | Mean IoU |
| Orientation sensitive | 0.91 | 0.96 | 0.92 | 0.9996 | 0.9998 | 0.9996 |
| Rotation invariant | 0.93 | 0.97 | 0.93 | 0.9992 | 0.9997 | 0.9992 |

Table S1. Quantitative performance on the synthetic texture benchmark. Agreement between FRESH3D annotations and known ground-truth classes for orientation-sensitive and rotationinvariant analysis. Results are reported for the complete synthetic volume (transition-map threshold 255/255) and for regions with limited texture mixing (voxel values lower than 127/255). Performance was evaluated using the adjusted Rand index (ARI), Hungarianmatched accuracy (HMA) and mean intersection-over-union (IoU). The restricted evaluation excludes the most strongly mixed transition regions.

| Transition prob. threshold | | 255/255 | | | 127/255 | | |
| --- | --- | --- | --- | --- | --- | --- | --- |
| Mode | label | IoU | Precision | Recall | IoU | Precision | Recall |
| Orientation sensitive | 0 | 0.91 | 0.92 | 0.98 | 0.9997 | 0.9997 | 1.0000 |
| | 1 | 0.92 | 0.97 | 0.95 | 0.9998 | 0.9999 | 0.9998 |
| | 2 | 0.91 | 0.95 | 0.96 | 0.9996 | 0.9996 | 1.0000 |
| | 3 | 0.92 | 0.93 | 0.99 | 0.9992 | 0.9992 | 1.0000 |
| | 4 | 0.93 | 0.98 | 0.94 | 0.9997 | 1.0000 | 0.9997 |
| | 5 | 0.93 | 0.94 | 0.98 | 1.0000 | 1.0000 | 1.0000 |
| | 6 | 0.93 | 0.99 | 0.94 | 0.9999 | 1.0000 | 0.9999 |
| | 7 | 0.92 | 0.98 | 0.93 | 0.9990 | 1.0000 | 0.9990 |
| Rotationally invariant | 0 | 0.88 | 0.92 | 0.95 | 0.9976 | 0.9976 | 1.0000 |
| | 1 | 0.93 | 0.95 | 0.98 | 0.9999 | 0.9999 | 1.0000 |
| | 2 | 0.95 | 0.99 | 0.96 | 0.9997 | 0.9999 | 0.9998 |
| | 3 | 0.94 | 0.99 | 0.96 | 0.9989 | 1.0000 | 0.9989 |
| | 4 | 0.95 | 0.97 | 0.98 | 0.9998 | 0.9998 | 1.0000 |

Table S2. Class-wise performance of FRESH3D on the synthetic benchmark. Intersectionover-union (IoU), precision and recall for each ground-truth texture class after matching predicted cluster labels to reference labels. Results are shown for the full synthetic volume (transition-map threshold 255/255) and for regions with limited texture mixing (threshold 127/255), separately for orientation-sensitive and rotation-invariant analysis. The latter contains five classes because textures related by rigid three-dimensional rotation are grouped together.

##### *Reproducibility*

Run-to-run reproducibility was quantified using the adjusted Rand index (ARI) between pairs of independently generated annotations. To reduce computation time, scores were evaluated using a randomly selected 30% of voxel positions for each comparison. For the grayscale dataset, 20 runs were performed with nine initial BGMM components; 16 resulted in eight effective classes and were analyzed separately to examine variability at a fixed class count.

Pairwise ARI values among these 16 runs were used to construct a similarity graph, connecting runs when ARI exceeded 0.81. Connected components identified groups of recurring annotation solutions. Class-specific reproducibility was evaluated separately within each group of eight-class annotations. For each reference annotation, corresponding labels in the other runs of the same group were identified by maximizing their Jaccard overlap with the reference class. To quantify the spatial reproducibility of the cubic-membrane domain, one representative run from a selected group was used to identify the target class, which was then matched across all runs belonging to that group. The resulting binary masks were averaged to obtain a voxel-wise consensus map, representing the fraction of runs assigning each voxel to the matched membrane class. The consensus core was defined as voxels supported by at least 80% of the runs, and its relative volume was calculated with respect to the majority-vote membrane region, defined by at least 50% support. The resulting core fraction was 0.87.

Binary dataset.

| | ARI | AMI | FMI |
|---|---|---|---|
| Orientation-sensitive | 0.91 | 0.89 | 0.93 |
| Rotation-invariant | 0.93 | 0.91 | 0.95 |

Grayscale dataset.

| | | | |
|---|---|---|---|
| Rotation-invariant | 0.78 | 0.75 | 0.82 |

Table S3. Run-to-run reproducibility of texture annotations in biological datasets. Mean pairwise adjusted Rand index (ARI), adjusted mutual information (AMI) and Fowlkes–Mallows index (FMI) between independently generated annotations. The binary stereom dataset was evaluated using ten runs per descriptor mode. For the grayscale FIB-SEM dataset, the reported values describe the sixteen runs producing eight effective texture classes, out of twenty runs initialized with nine Bayesian Gaussian mixture components. Pairwise comparisons were evaluated on randomly sampled voxel positions as described above.

Grayscale dataset – class stability scores for the specific textures.

| | Stability score | Core Fraction (80%) |
|---|---|---|
| cubic membranes | 0.81 | 0.87 |
| Background | 0.96 | |
| Nucleus | 0.88 | |
| Mitochondria and other electron dense intranuclear regions | 0.83 | |

Table S4. Reproducibility of individual texture classes in the grayscale FIB-SEM dataset. Mean Jaccard overlap of corresponding texture classes across repeated annotations belonging to recurrent eight-class solution groups. Class labels were matched using their overlap with a reference annotation. For the cubic-membrane class, the table additionally reports the consensus-core fraction, defined as the volume assigned to the matched class in at least 80% of runs divided by the majority-vote region supported by at least 50% of runs within a selected group. Other texture classes were not evaluated using this core-fraction measure.

#### 6) Materials and Methods *µCT*

CT data were collected as described in another study[2]. Briefly, specimen of *S. purpuratus* were supplied by the Rosco biological station of Sorbonne University (France). Animals were sacrificed and cleaned of all soft tissues using 5% sodium hypochlorite (NaClO) solution for 6 h, before being extensively rinsed with distilled water and air-dried. Entire skeletons (tests) were carefully broken apart, and intact, individual test plates were collected for tomography.

Absorption contrast tomography imaging was performed at the ANATOMIX (‘Advanced Nano-tomography and Imaging with coherent X rays’) beamline of the Synchrotron SOLEIL facility located in Gif-sur-Yvette, France (Experiment Title: “Three-dimensional quantification of complex skeletal architectures in sea urchins”, Proposal #20200811). Individual test plates were glued on object holders (with the primary axis in the vertical position). Due to the field of view and resolution dilemma, 3–4 separate scans, vertically stacked, were acquired and registered, resulting in complete 3D volume acquisition of entire test plates. Tomographic projections were gathered in half acquisition mode (180° sample rotation, Delta Tomo 1Tx=−1.2 mm) with final volumes of about 4 × 4 × 2 mm and isometric voxel sizes of 1.3 µm. The setting included the Orca Flash v4 revolver detector, a 5-fold objective and a 20 µm Gold filter. Reconstruction was performed on site.

#### *FIB-SEM*

50,000 A549 ATCC cells were seeded onto 12 mm coverslips coated with poly-L-lysine and with sputtered gold markers. On the following day, cells were infected with AdV-WT at 37°C for 42 hours, Coverslip were fixed with 2.5 % glutaraldehyde (Electron Microscopy Sciences, #16220) in 0.1 M sodium cacodylate buffer overnight at 4°C. Afterwards, they were post-fixed with 1% OsO4 in 0.1 M sodium cacodylate buffer for 1 h at 0 °C and 1% aqueous uranyl acetate for 1 h at 4 °C. Samples then were dehydrated in an ethanol series followed by embedding in Epon/Araldite (Sigma-Aldrich) and polymerized at 60 °C for 28 h. After removal of the coverslips, resin blocks were mounted on a standard SEM stub using conductive carbon and coated with a 1.8 nm carbon layer by electron beam evaporation to render the sample conductive. Ion milling and image acquisition were performed simultaneously in an Auriga 40 Crossbeam system using the ATLAS 3D hardware and software package (Fibics AtlasEngine 5.3.5.27; Zeiss & Fibics Inc.). After locating the region of interest, a coarse trench was milled at 16 nA and 30 kV, followed by fine trench milling at 2 nA and 30 kV. During serial image acquisition, ion milling was performed at 600 pA and 30 kV, with a milling increment of 5 nm per image. Imaging was carried out using an in-lens energy-selective backscattered electron detector (ESB) with a grid voltage of 508 V. Images were acquired at an accelerating voltage of 1.9 kV (30 µm aperture), with a dwell time of 9 µs. The pixel size was set to 5 nm and tiltcorrected to obtain isotropic voxels.

The acquired images were registered into a volumetric image stack using the TrakEM2 plugin for Fiji/ImageJ (Cardona et al., 2012) and denoised using the `napari-n2v` napari plugin implementing the noise2void[5] algorithm in 3D.

#### 7) Supplementary figures

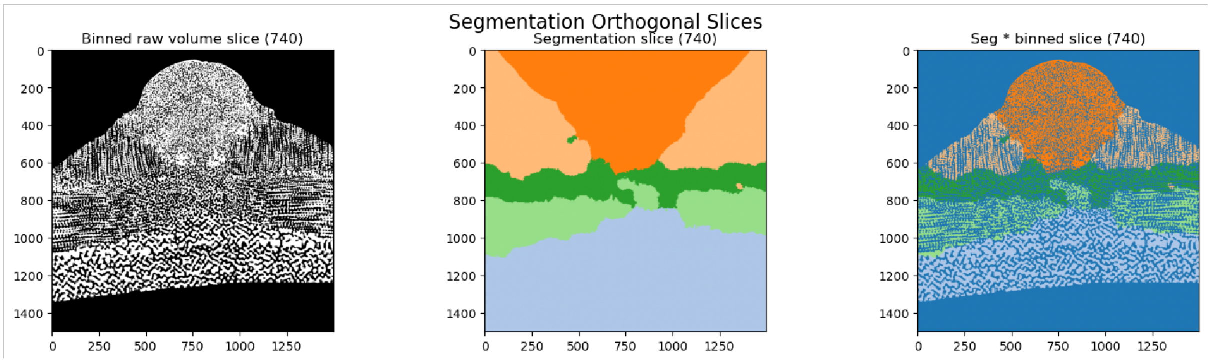


Fig. S1: *Preliminary texture annotation of the stereom volume.* Representative virtual section showing (left) the original binary dataset, (center) a coarse annotation obtained by spatially interpolating the cluster labels of randomly sampled training subvolumes, and (right) the corresponding annotation multiplied by the original binary mask. This preliminary map provides a rapid assessment of the spatial coherence and distribution of the identified texture classes before random-forest training and dense-grid inference.

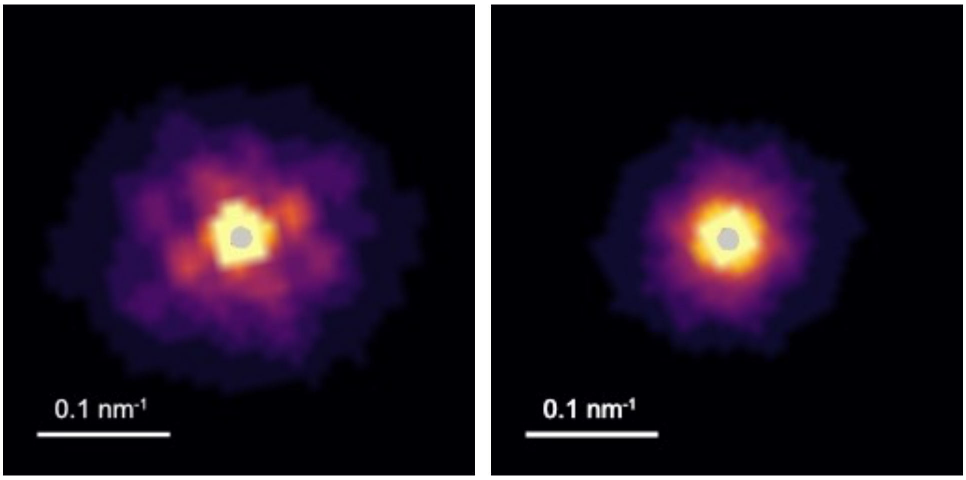


Fig. S2: *Fourier signatures of distinct cellular textures.* Representative virtual section through the 3D FT modulus smoothed with a gaussian kernel of 0.65 pixels, obtained from grayscale FIB-SEM subvolumes containing (left) an organized cubic-membrane network and (right) cytoplasmic material.

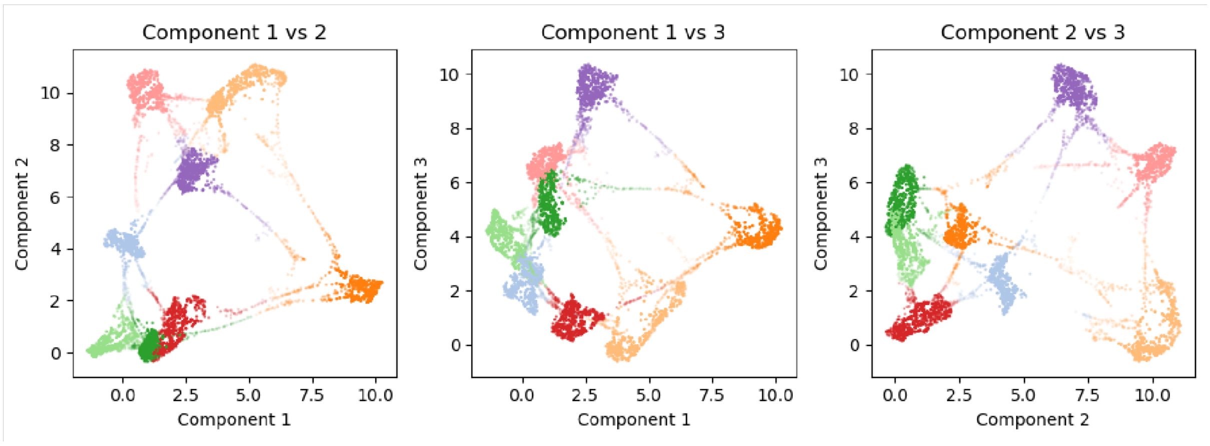


Fig. S3: *Clustering of synthetic texture descriptors in the UMAP embeddings space.* Pairwise projections of the UMAP representation of FRESH3D descriptors extracted from randomly sampled subvolumes of the synthetic benchmark. Colors distinguish the texture groups identified during clustering.

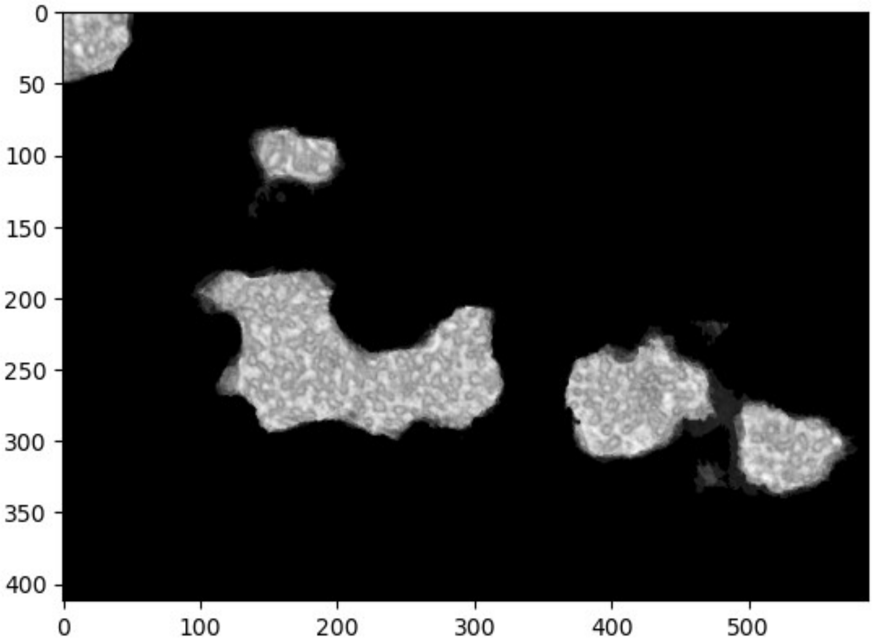


Fig. S4: Spatial reproducibility of the cubic-membrane annotation across repeated analyses. Representative virtual section of the grayscale FIB-SEM dataset showing the voxel-wise consensus map for the cubic-membrane class. The map was computed within one group of recurrent eight-class annotation solutions, using a representative run to identify the membrane class and matching the corresponding labels across the other runs. Each voxel's consensus value represents the fraction of runs in which it was assigned to the matched membrane class. The consensus core, defined by agreement in at least 80% of runs, occupies approximately 87% of the majority-vote membrane region, defined by agreement in at least 50% of runs.

### References


(1) Moisan, L. Periodic Plus Smooth Image Decomposition. *J Math Imaging Vis* **2011**, *39* (2), 161–179. https://doi.org/10.1007/s10851-010-0227-1

(2) Seidel, R.; Handrich, K.; Albéric, M.; Perrin, J.; Joester, D.; Politi, Y.; Bertinetti, L. Comparative Structural Analysis of Stereom Polymorphs in the Sea Urchin Test. *Faraday Discuss.* **2025**. https://doi.org/10.1039/D5FD00033E

(3) Sainburg, T.; McInnes, L.; Gentner, T. Q. Parametric UMAP Embeddings for Representation and Semisupervised Learning. *Neural Computation* **2021**, *33* (11), 2881–2907. https://doi.org/10.1162/neco_a_01434

(4) McInnes, L.; Healy, J.; Astels, S. Hdbscan: Hierarchical Density Based Clustering. *Journal of Open Source Software* **2017**, *2* (11), 205. https://doi.org/10.21105/joss.00205

(5) Krull, A.; Buchholz, T.-O.; Jug, F. Noise2Void - Learning Denoising From Single Noisy Images. In *2019 IEEE/CVF Conference on Computer Vision and Pattern Recognition (CVPR)*; IEEE: Long Beach, CA, USA, 2019; pp 2124–2132. https://doi.org/10.1109/CVPR.2019.00223
